# Epigenomic modifications enable cell fate adaptation post tumor suppressor loss

**DOI:** 10.64898/2026.12.21.775690

**Authors:** M. Laisné, M. Schwartz, A. Schwager, A. Midoun, C. Landragin, W. Sun, E. Moutaux, M. Miranda, S. Besson-Girard, D. Dupré, M. Lambault, M. Puerto, S. Chauvin, A. Walczak, T. Mora, L. Perié, C. C Vallot

**Affiliations:** CNRS UMR3244, Institut Curie, Université PSL, Paris, France; Translational Research Department, Institut Curie, Université PSL, Paris, France; Department of Genetics, Institut Curie, Université PSL, Paris, France; Laboratoire de Physique de l’Ecole Normale Supérieure, Centre National de la Recherche Scientifique (CNRS), Université PSL, Sorbonne Université, Université Paris-Cité, Paris, France; Single-Cell Initiative, Institut Curie, Université PSL, Paris, France; Biogipuzkoa Health Research Institute, San Sebastián, Spain; IKERBASQUE: The Basque Foundation for Science, Bilbao, Spain

## Abstract

Cancer-driving mutations can persist in normal tissues for extended periods without leading to tumour formation, yet the molecular adaptations that enable mutant cells to survive and evolve under oncogenic stress remain poorly understood. Here, we combine in vivo lineage tracing with ultra-low-input multi-omic profiling to reconstruct clonal, transcriptional and epigenomic trajectories of rare Brca1/Trp53-deficient mammary epithelial cells before tumour formation. We identify a reproducible sequence of pre-tumoural phases, beginning with an acute interferon-associated stress response and followed by progressive acquisition of cancer-associated transcriptional programs. Rather than converging on a single pre-tumoural state, expanding clones progressively broaden their functional repertoire by giving rise to transcriptionally and epigenomically heterogeneous cells that simultaneously activate multiple adaptive programs. This functional diversification is accompanied by epigenomic relaxation of cell identity constraints, enabling mutant luminal cells to generate progeny with alternative epithelial identities and providing direct evidence of *in vivo* cellular plasticity. Multi-omic reconstruction further reveals that basal-like cells arise through incomplete epithelial reprogramming, occupying hybrid luminal–basal states that emerge early along the pre-tumoural trajectory and retain restricted functional repertoires. Together, our findings reveal that adaptation to oncogenic stress proceeds through progressive functional diversification, cellular plasticity and exploration of alternative epithelial identities, rather than convergence on a single pre-tumoural state.

## Introduction

Healthy mammary epithelial cells accumulate driver mutations in multiple oncogenes and tumour suppressor genes^1–3^, in particular more than 1% of epithelial cells carry aberrant copy number variations with some occurring as early as puberty^4,5^. Nonetheless, tissue homeostasis and cell competition can efficiently eliminate or constraint the expansion of most mutant cells, preventing malignant transformation^6^. This creates a prolonged period between the acquisition of oncogenic mutations and tumour formation, during which only a small fraction of mutant cells ultimately survives and expands. How these cells adapt to oncogenic stress throughout this prolonged period remains poorly understood, as it has remained largely inaccessible to study. This has limited our ability to identify the determinants of pre-tumoural evolution and related biomarkers for cancer prevention and early detection.

Accumulating evidence indicates that oncogenic alterations can alter cell identity. In the mammary gland, oncogenic perturbations enable luminal cells to acquire alternative epithelial states, including mature alveolar- and basal-like features^7–12^. Functional studies further demonstrated that pathways such as RANK^13^ and NF-κB^14^ promote the expansion of DNA-damaged luminal progenitor cells and favor their acquisition of basal-like characteristics. Consistent with these observations, pre-tumoural mammary glands from *BRCA1*-mutation human carriers display altered epithelial composition and increased dysregulation of epithelial identity^15,16^, including the emergence of luminal cells expressing myoepithelial-associated features. Beyond the mammary gland, study of early lung and pancreatic tumourigenesis revealed progressive increase in transcriptional heterogeneity before tumour formation^17,18^. Recent multi-colour lineage-tracing studies further showed that *Brca1/Trp53*-deficient and wild-type epithelial clones display remarkably similar dynamics within normal mammary glands, with most clones undergoing elimination through tissue turnover^19^. These findings suggest that oncogenic mutations alone are insufficient to drive clonal dominance. Further, the mechanisms that allow a small fraction of mutant cells to survive and progressively expand prior to tumour initiation remain poorly understood. Because these cells are exceptionally rare, it remains difficult to determine how they adapt to oncogenic stress, which cellular states emerge and how these changes are coupled to clonal expansion.

Resolving pre-tumoural trajectories requires following rare mutant cells over time, simultaneously reconstructing their clonal history and measuring their molecular state. To address this, we combine *in vivo* lineage tracing with ultra-low-input multi-omic profiling to reconstruct the clonal, transcriptional and epigenomic evolution of *Brca1/Trp53*-deficient mammary epithelial cells throughout the prolonged latency period preceding tumour formation. This approach links clonal dynamics to molecular states at single-cell resolution, revealing how mutant cells progressively adapt and diversify during pre-tumoural evolution.

## Tracking rare mutant cells during pre-tumoural evolution

To track rare mutant cells with tumour suppressor loss but prior to tumour initiation, we generated a lineage-traceable Brca1-deficient mouse model by crossing the Blg-Cre *Trp53^fl/fl^ Brca1^fl/fl^* strain, which develops basal-like breast tumours^20^, with the *DRAG in vivo* lineage-tracing reporter mouse^21^. In this system, Cre activation in a subset of ER- luminal progenitors (LP) cells simultaneously induces homozygous deletion of *Brca1* and *Trp53*, expression of GFP, and generation of a unique heritable lineage barcode through a transgenic V(D)J recombination cassette (**Fig. 1a**). GFP expression enables direct visualization and isolation of rare mutant cells during the pre-tumoural period (**Fig. 1b**), whereas DRAG-derived barcodes provide a heritable record that can be recovered by sequencing, allowing the reconstruction of clonal relationships and cell-fate trajectories throughout pre-tumoural evolution.

**Figure 1.**
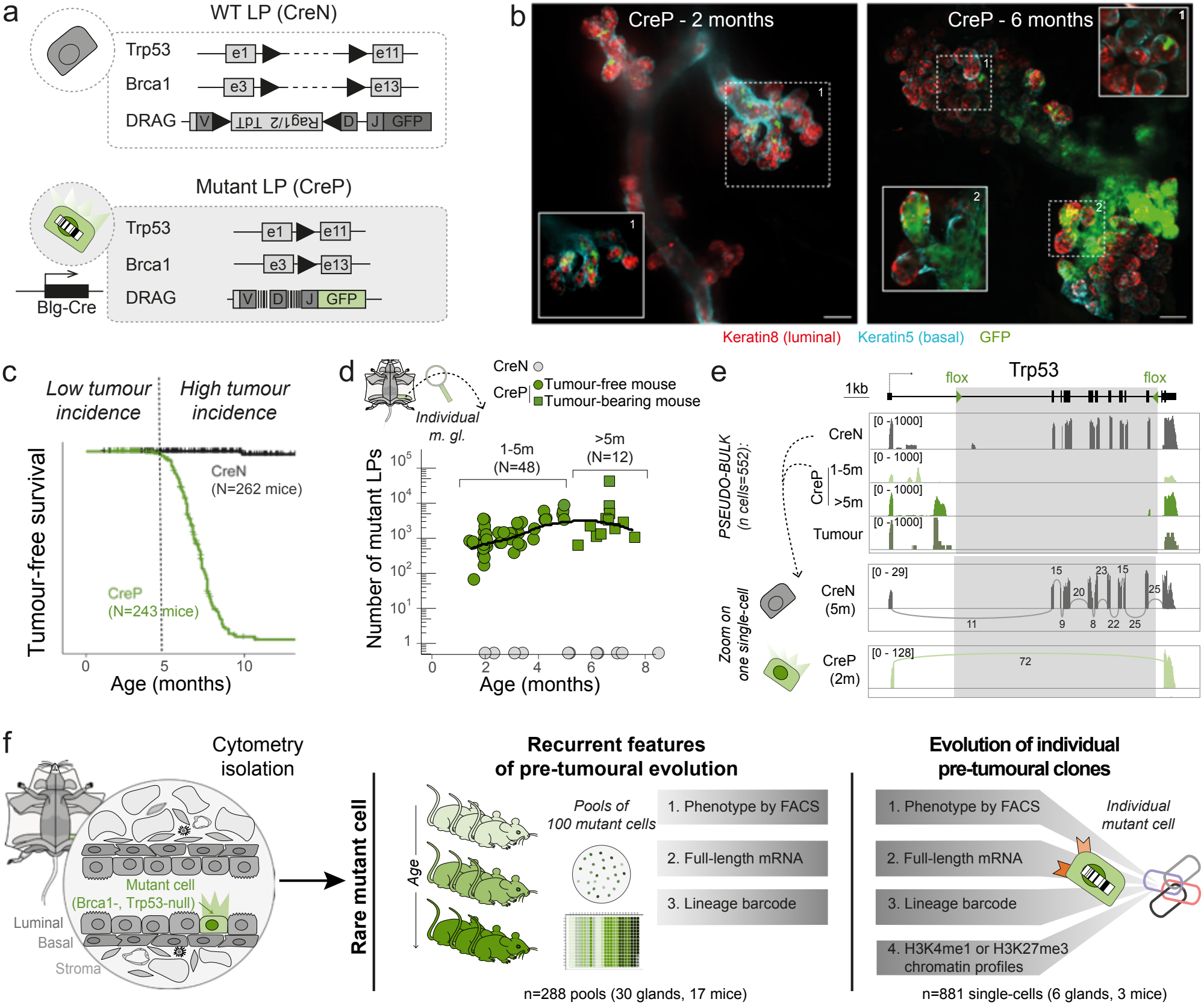
Tracking pre-tumoural evolution through *in vivo* lineage tracing and ultra-low-input multi-omics **(a)** Genetic strategy for the specific deletion of both *Brca1* and *Trp53* alleles in Blg+ luminal progenitor (LP) cells of the mammary gland. Cre-mediated recombination also targets the DRAG transgene, leading to GFP reporter activation and the generation of a unique molecular barcode through V(D)J recombination. Wild-type (WT) LPs were isolated from Cre-negative (Blg-Cre -/- ; CreN) control mice, whereas mutant pre-tumoural LPs correspond to GFP+ LPs from Cre-positive (Blg-Cre+/- ; CreP) littermate mice. **(b)** Whole-mount imaging of cleared mammary glands from tumour-free CreP animals at 2 months and 6 months, stained with Krt8 (luminal marker, red) and Krt5 (basal marker, cyan). The GFP signal is shown in green, and nuclei (DAPI-stained), in blue. Zoomed confocal plans are shown. Scale bar, 100 µm. **(c)** Tumour-free survival of CreP mice (n=505 mice, median survival = 6.8 months). **(d)** Total number of epithelial GFP+ cells detected by cytometry after digestion, staining and analysis of whole individual mammary glands. CreN mice are depicted in grey, and CreP mice in green. Forty-height individual mammary glands samples (numbers are indicated in brackets) from 22 CreP mice, together with 12 CreN control mice, were profiled. Mean number of GFP+ cells per gland, 2,675. **(e)** Upper panel: Pseudo-bulk coverage tracks across the *Trp53* locus from sorted populations (epithelial cells from CreN mice, GFP+ epithelial cells from CreP mice collected at different ages, and tumour cells). Lower panel: Single-cell coverage and splice junction (sashimi) plots for the *Trp53* locus from individual cells: (top) a CreN luminal cell, and (bottom) a CreP GFP+ luminal cell from a 2-months old mouse, showing loss of exonic regions flanked by loxP sites. **(f)** Experimental strategy on GFP+ mutant cells of individual mammary glands from CreP mice. Mutant epithelial cells were collected from mammary glands of tumour-free mice and from juxta-tumour or contralateral mammary glands of tumour-bearing mice. Two types of strategies are depicted. First, a population-based (“mini-bulk”) approach using multiple pools of 100 cells from 30 individual mammary glands to identify recurrent molecular features associated with pre-tumoural evolution. Second, a single-cell multi-omic approach applying the same three profiling layers - cytometry phenotyping, full-length RNAseq (FLASH-seq) and lineage barcode analysis - to individual cells, with the addition of chromatin profiling (CUT&Tag) as a fourth molecular layer.

All mice developed mammary tumours, with a median time to tumour onset of 6.8 months (N = 158; **Fig. 1c and Extended Data Fig 1a**). Given that recombination is initiated shortly after puberty (around 1.5 months)^20^, this delay corresponds to several months of evolution following *Brca1* and *Trp53* loss, providing an opportunity to reconstruct the evolutionary trajectories preceding tumour initiation. Based on tumour incidence in our cohort, we defined two major pre-tumoural time phases. Prior to 5 months, tumour occurrence remained rare (<5% of animals), while mutant epithelial cells progressively accumulated. After 5 months, we observed a sharp increase in tumour incidence together with a plateau in mutant cell abundance, representing approximately 5% of epithelial cells per gland (**Fig. 1c,d and Extended Data Fig. 1b–f**). We defined the extended period of clinically silent evolution between Brca1 and Trp53 loss and tumour initiation as the latency period.

To validate the reporter system, we characterized GFP-expressing cells throughout the latency period. Consistent with early post-pubertal Cre activity^20^, GFP+ epithelial cells were readily detected from 1.5 months of age by flow cytometry and whole-mount imaging (**Fig. 1b,d and Extended Data Fig. 1b–i**). Within the epithelial compartment, GFP expression specifically marked cells with efficient deletion of *Brca1* and *Trp53* (**Extended Fig. 1j,k**). Accordingly, single-cell full-length transcriptome profiling detected recombined *Trp53* transcripts in individual GFP+ epithelial cells as early as two months of age (**Fig. 1e and Extended Data Fig. 1l**). Unless otherwise stated, we therefore refer to GFP+ epithelial cells as mutant cells.

Given the rarity of mutant cells (with as few as 37 mutant cells in some mammary glands - **Fig. 1d**), we next developed two dedicated ultra-low-input approaches capable of capturing clonal dynamics together with transcriptomic or epigenomic heterogeneity (**Fig. 1f**). We first optimized full-length transcriptome profiling together with lineage-barcode detection from small pools of mutant cells (**Extended Data Fig. 2a-d**). We generated 288 mini-bulk transcriptomes from pools of approximately 100 mutant cells isolated from 30 mammary glands across 17 mice, spanning both the low and high tumour incidence phases of latency (from 1.5 to 7.7 months, **Extended Data Fig. 2e**). These included mammary glands from tumour-free mice and juxta-tumour or contralateral glands from tumour-bearing mice. By profiling between 1 and 29 pools per gland, we captured both intra-gland heterogeneity and inter-individual variability, representing a total of 26,246 mutant cells (32–2,962 cells per gland; **Extended Data Fig. 2e-h**). This data enabled reconstruction of transcriptional changes across glands and animals while simultaneously quantifying clonal expansion throughout the latency period.

To determine how individual mutant cells contribute to these population-level changes, we next developed a matched multi-omic strategy integrating cellular phenotype, transcriptome, chromatin state and clonal information from individual mutant cells. Existing single-cell multi-omic solutions require over 10,000 cells as input^22,23^, making them unfit to determine the levels of heterogeneity among rare pre-tumoural cells. We therefore adapted our recently developed high-resolution OneCell CUT&Tag approach suitable for ultra-low input^24^ to simultaneously recover lineage barcodes, full-length transcriptomes and chromatin profiles from the same cell (**Extended Data Fig. 3a-b**). To capture complementary regulatory states, we profiled individual cells for either permissive chromatin (marked by H3K4me1) or repressive chromatin (marked by H3K27me3). Optimization of lineage barcode recovery from full-length transcriptomes enabled us to retrieve clonal information for approximately 70% of profiled cells (**Extended Data Fig. 3c-f**). In parallel, the workflow generated high-quality transcriptomic and epigenomic profiles, with a median of more than 1,000 detected genes (UMI-associated reads) and 3,046 unique chromatin fragments per cell (**Extended Data Fig. 3g**).

Because identical lineage barcode rearrangements occasionally arise independently, we estimated barcode generation probabilities^25^ and controlled for barcode recurrence in both mini-bulk and single-cell analyses (**Extended Data Fig. 4**). Together, these complementary datasets provide a multi-scale framework to resolve the cellular, clonal and epigenomic evolution of *Brca1-Tp53*-deficient mammary epithelial cells during the prolonged latency period preceding tumour initiation.

## Adaptation to oncogenic stress proceeds through sequential phases

To identify recurrent molecular changes occurring during the latency period, we analysed the population-scale transcriptome dataset generated from mutant pre-tumoural cells collected across multiple time points. Principal component analysis revealed that two of the main axes of transcriptional variation strongly correlated with age (**Fig. 2a**, **Extended Data Fig. 5a–d**). Leveraging these components, we constructed a transcriptomic pseudo-time of pre-tumoural progression. We also observed deviations in individual glands and, in some cases, entire animals, which appeared to be molecularly “advanced” or “delayed” relative to their age (**Fig. 2a**).

**Figure 2.**
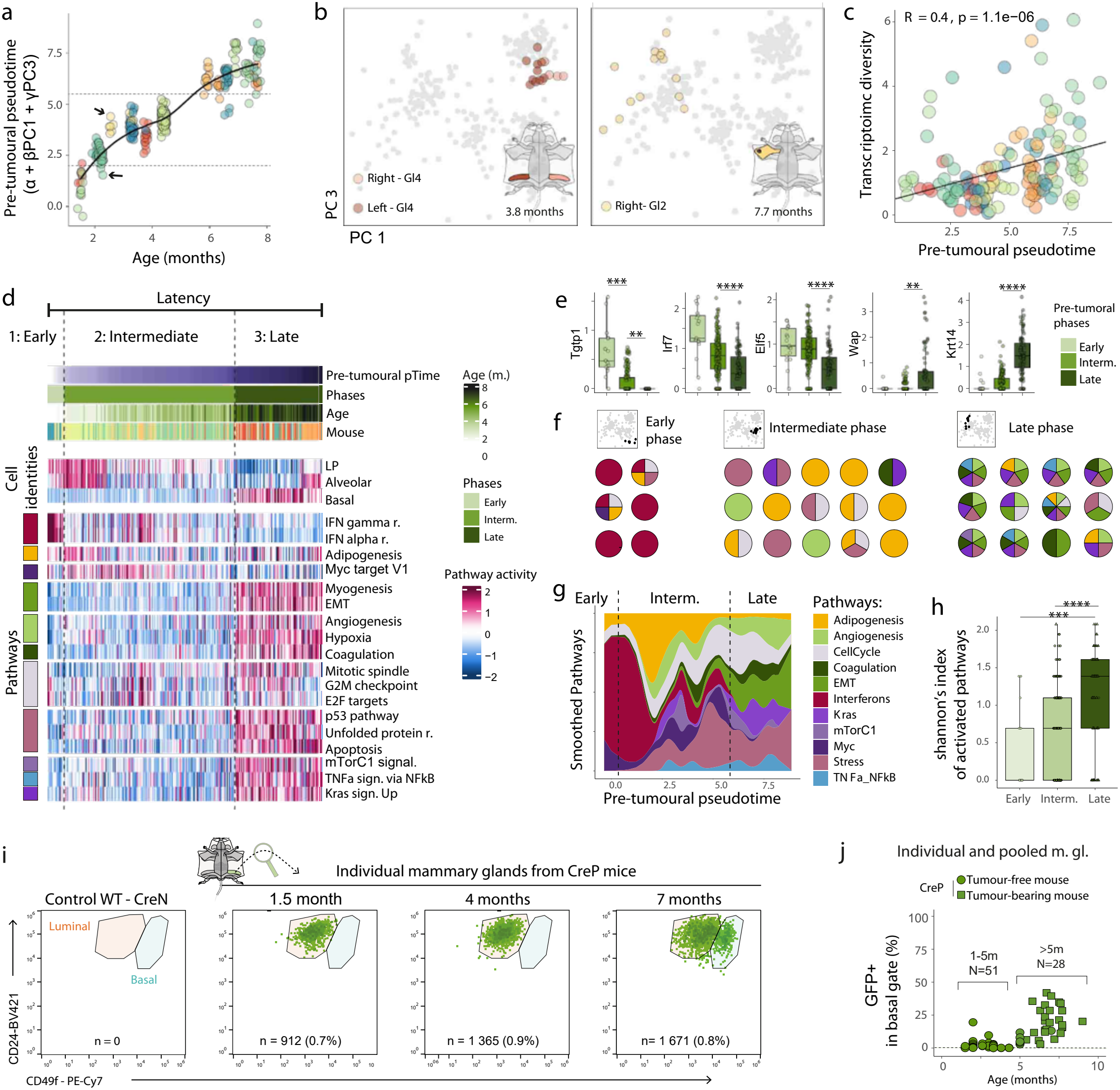
Molecular trajectories reveal sequential stages of pre-tumoural evolution **(a)** Reconstruction of pre-tumoural pseudotime from a linear combination of age-associated principal components. Each dot represents one mini-bulk transcriptome from pre-tumoural mutant cells and is coloured by mouse of origin. Arrows indicated examples mini-bulk samples that appears to be molecularly “advanced” or “delayed” relative to their age. **(b)** Representative examples of mini-bulks from a 3.8-months-old (left) and 7.7-months-old (right) mice projected onto PCA space, illustrating the progressive increased intra-sample heterogeneity during pre-tumoural progression. Colours indicate the mammary gland of origin, as shown in schematic in the right lower corner. **(c)** Transcriptomic diversity, quantified as the distance of each sample to the centroid of its mammary gland, plotted as a function of pre-tumoural pseudotime. The line indicates the fitted regression, and the reported statistics correspond to Spearman’s rank correlation. **(d)** Heatmap of Hallmark pathway (MSigDB) activities significantly associated with pre-tumoural pseudotime. Columns correspond to individual mini-bulk samples of mutant cells ordered by pseudotime. Samples are annotated by pre-tumoural pseudotime, pre-tumoural phase assignment based on PCA, age (in months), tumour-bearing status and mouse of origin. Pathway activities were estimated from gene set enrichment scores and scaled across samples. pTime, pre-tumoural pseudotime. **(e)** Expression of representative genes associated with distinct stages of pre-tumoural progression. Box plots show the median and interquartile range. Statistical significance was assessed using two-sided Wilcoxon rank-sum tests. **(f)** Representative samples (from three mice aged 1.5 months, 2.2 months and 6.9 months) falling into early, intermediate, and late pre-tumoural phases according to pseudotime reconstruction in panel (a), and projected onto PCA space, together with their corresponding activated pathway compositions inferred from transcriptomic data. Activated pathways were considered active when their score exceeded the cohort-wide mean + 1 s.d. Pie charts indicate the relative abundance of each activated pathway within individual mini-bulk samples. The colour code is the same as in panels (g) and (h). **(g)** Smoothed dynamics of activated pathways abundances along pre-tumoural pseudotime estimated using generalized additive models (GAMs). **(h)** Shannon diversity index of activated pathways across pre-tumoural phases. Diversity increases progressively during pre-tumoural evolution (one-way ANOVA, p-value = 5.5 × 10⁻⁸). Pairwise comparisons were performed using Tukey’s *post hoc* test. ***, p-value < 0.001; ****, p-value < 0.0001. Box plots show the median and interquartile range. **(i)** Representative flow cytometry profiles obtained of gated epithelial GFP+ cells, isolated from individual mammary glands coming from mice at different ages. Gates represent reference luminal and basal cell populations, based on the expression of the surface markers CD24 and CD49f. Number of detected GFP+ cells are displayed, with the % of total cells in brackets. **(j)** Fraction of epithelial GFP+ cells falling into the Basal gate according to mouse age. Number of profiled samples (individual mammary glands or pools of mammary glands from the same mouse) is indicated.

Repeated sampling of individual mammary glands further revealed a progressive increase in intra-gland heterogeneity over time. Samples from young mice (3.8 months old) remained confined to a restricted region of the principal component space, whereas late-stage mammary glands from older mice (7.7 months-old) became increasingly dispersed, reflecting progressive diversification of transcriptional states along the pre-tumoral progression (**Fig. 2b,c**).

Projection of pathway activities along pseudo-time uncovered a reproducible sequence of molecular events across mice, partitioning pre-tumoural evolution into three major phases (**Fig. 2d**, **Extended Data Fig. 5e-i**). The earliest phase, detected shortly after tumour suppressor loss, was characterized by activation of interferon and innate immune signaling pathways, including high expression of the interferon regulators *Irf3/7,* interferon-stimulating genes *Isg15* and *Tgtp1,* the pro-inflammatory cytokine *Cxcl10* and several antigen-presentation molecules (e.g., *Cd74* and *H2-Aa*) (**Fig. 2d-g, Extended Data Fig. 5h,i**). Given the role of Brca1 in genome maintenance, this response likely reflects acute genotoxic stress induced by tumour suppressor loss^26^.

This initial stress-response phase was followed by a second phase, spanning approximately two to five months of age and still associated with low tumour incidence, during which transcriptional heterogeneity increased across glands and mice. The early interferon-associated transcriptional program was attenuated, with progressive downregulation of interferon response genes such as *Irf3/7*, *Isg15* and *Tgtp1/2* (**Extended Data Fig. 5h,i)**. During this period, mutant cells displayed transient activation of Myc, adipogenesis-associated program, and developmental regulators linked to changes in epithelial identities (*Sox14*), together with sporadic activation of multiple cancer-associated hallmarks (**Fig. 2d–g**).

The third phase, emerging after five months and coinciding with increased tumour incidence, was characterized by progressive attenuation of the luminal identity (*Elf5*) together with the activation of alternative epithelial programs, including alveolar (*Wap*) and basal (*Krt14*) features (**Fig. 2d–e**). This is in line with previous analysis of aberrant alveolar and basal differentiation during mammary tumourigenesis^9,11^. Late-phase mutant population accessed an expanded repertoire of transcriptional programs, compared to earlier phases (**Fig. 2f,h** and **Extended Data Fig. 5f,g**). These programs included several cancer-related pathways, such as the epithelial-to-mesenchymal transition (*Vim*, *Serpine1*, *Slpi*, *Col1a2*), mitotic and chromosome-segregation programs (*Cenpa/e/f, Top2a, Ccnb2*) and metabolic adaptation with increased lipid scavenging (*Deptor, Cd36*, *Fabp4*, *Chac1*), together with reduced expression of oxidative phosphorylation genes (*Cox7b/c*) and inflammatory niche remodelling through induction of myeloid-recruiting cytokines (e.g., *Cxcl12*^27^, *Csf1* and *Ccl2/7/9*) (**Fig. 2e**, **Extended Data Fig. 5h,i**).

To independently validate the temporal framework inferred from transcriptomic pseudo-time, we monitored mutant-cell phenotypes by flow cytometry throughout the latency period. While most mutant cells initially displayed a luminal phenotype, the proportion exhibiting basal features increased markedly after five months, coinciding with the onset of elevated tumour incidence (**Fig. 2i, j and Extended Data Fig. 5j**).

Together, these findings indicate that adaptation to oncogenic stress proceeds through a reproducible sequence of pre-tumoural phases, beginning with a genotoxic stress response and culminating in the progressive acquisition of alternative epithelial identities and cancer-associated transcriptional programs.

## Progressive diversification at clonal and cellular scales

We next investigated how the expansion of the transcriptomic repertoire emerged during latency, marked by the acquisition of multiple cancer-associated programs. Specifically, we asked whether this diversity resulted from changes in clonal composition, the coexistence of distinct cellular states within expanding clones, or the accumulation of multiple programs within individual mutant cells. To address these possibilities, we combined our ultra-low-input approaches with lineage tracing to simultaneously resolve clonal architecture and the molecular states of individual mutant cells.

We first characterized the clonal architecture of mutant epithelial cells throughout the latency period using complementary imaging- and lineage barcode-based approaches. Immunofluorescence analysis revealed progressive expansion of GFP+ mutant patches, from isolated cells at two months of age to multicellular clusters spanning several thousand µm² at later stages (**Fig. 3a,b, Extended Data Fig. 6a,b**). This growth was accompanied by increasingly heterogeneous spatial distributions of mutant cells across mammary trees, with older mice (>5 months) showing large fractions of ducts entirely devoid of mutant cells coexisting with ducts extensively colonized by mutant cells, consistent with local clonal competition and selection. These observations agree with previous lineage-tracing studies of pre-tumoural mammary epithelium dynamics^19^. To quantify these dynamics at higher resolution, we combined DRAG lineage tracing with targeted barcode recovery from our population-level mini-bulk transcriptomic dataset (**Fig. 3c, Extended Data Fig. 2 and Extended Data Fig. 6c**). The total number of detectable clones remained stable throughout the latency period, averaging approximately 100 clones per gland (**Fig. 3d,e and Extended Data Fig. 6d**). Consequently, the increase in mutant cell numbers was primarily driven by expansion of pre-existing clones rather than the emergence of new mutants. Clonal growth occurred predominantly during the first months of latency and became more limited after five months of age, consistent with locally constrained expansion. Expanded clones nevertheless coexisted with numerous smaller clones throughout the latency period (**Fig. 3e-f, Extended Data Fig. 6e**), indicating that pre-tumoural evolution occurs within a stable polyclonal ecosystem rather than being driven by the emergence of a single dominant clone.

**Figure 3.**
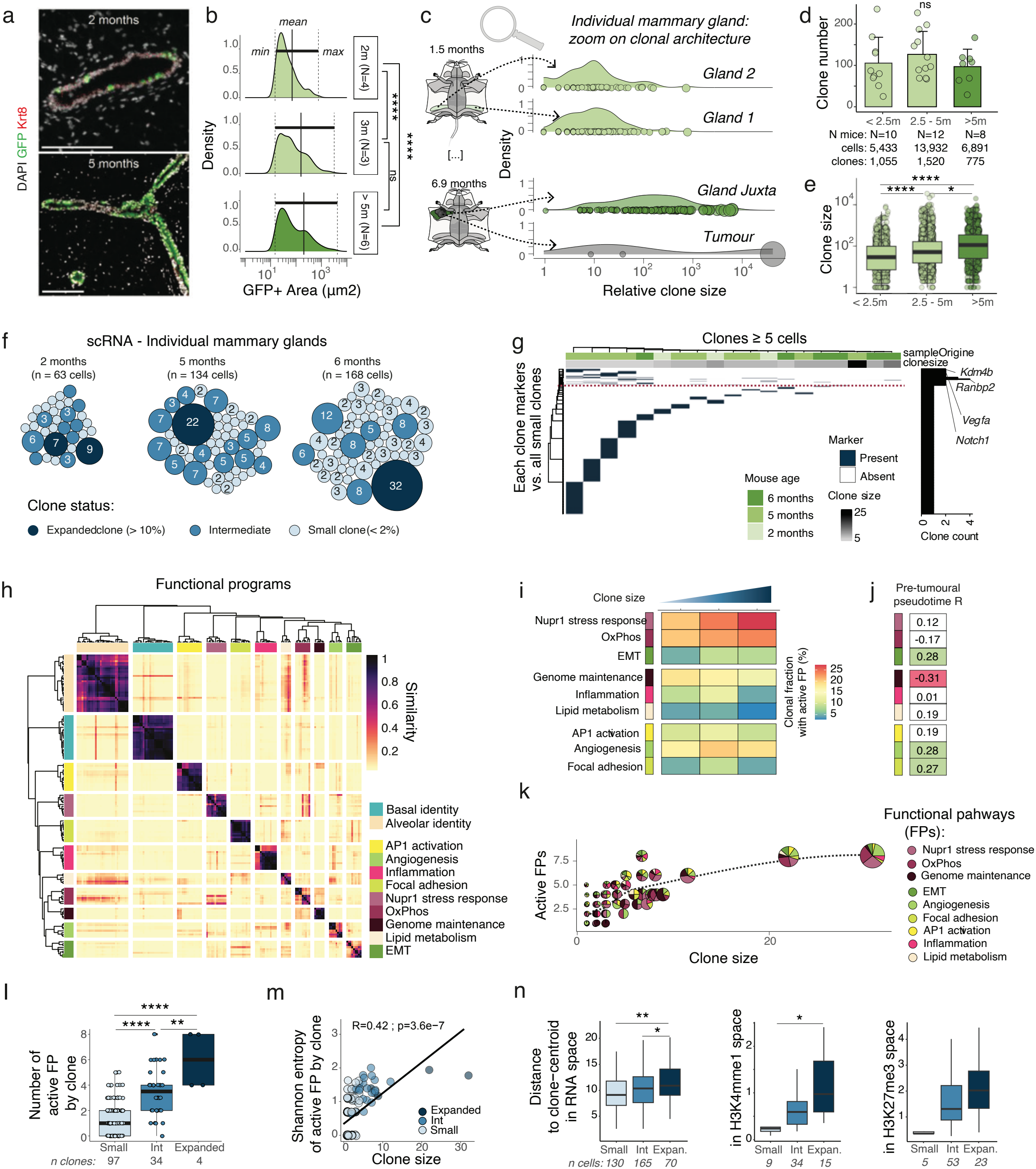
Clonal evolution promotes cell-state diversification **(a)** Representative immunofluorescence images showing the spatial distribution of GFP+ cells within pre-tumoural mammary glands from 2-months (upper) and 5-months (lower) of age CreP mice. **(b)** Size distribution of contiguous GFP+ patches quantified across multiple animals and regions. The number of analyzed animals is indicated. Kolmogorov–Smirnov test. ****, p-value < 0.0001. **(c)** Representative clone-size distributions from three individual mammary glands and one paired tumour from two CreP mice of different ages. Circle size is proportional to the fraction of barcode-associated UMIs detected for each clone by mini-bulk DRAG barcode RNA sequencing after barcode quality filtering (Extended Data Fig. 4). Juxta, juxta-tumoural mammary gland (non-tumour tissue from the tumour-bearing gland). **(d)** Number of distinct clones detected per mammary gland by mini-bulk DRAG barcodes analysis. Samples were grouped by mouse age: <2.5 months (n = 10), 2.5–5 months (n = 12), and >5 months (n = 7). Bars represent mean ± s.d. One-way ANOVA. **(e)** Estimated clone size, inferred from the number of barcode-associated UMIs detected per clone by mini-bulk DRAG barcodes analysis after quality filtering (Extended Data Fig. 4). Samples are grouped as in (d). Box plots show the median and interquartile range. One-way ANOVA followed by Tukey’s multiple-comparison test. ****, p-value < 0.0001; ;*, p-value < 0.05 **(f)** Clonal composition of three individual mammary glands profiled by full-length single-cell RNA sequencing (FLASH-seq) as part of the OneCell multi-omic workflow. Circle size is proportional to clone size and colour intensity indicates clonal fraction. Numbers indicate the number of cells assigned to each clone. **(g)** Heatmap showing clone-specific marker genes identified in single-cell dataset in clones containing at least five cells compared with all remaining clones. Recurrently upregulated genes shared across independent clones are highlighted. **(h)** Heatmap showing pairwise overlap between the top genes defining each functional program. Functional program annotations are indicated. **(i)** Fraction of cells activating each functional program (FPs) assessed by single-cell FLASH-seq according to clone size. **(j)** Correlation between selected functional programs and pre-tumoural progression. Molecular pseudotime was inferred from the mini-bulk dataset (Fig. 2) and projected onto single cells. **(k)** Number of active functional programs (FPs) assessed by single-cell FLASH-seq according to clone size. Pies show the FP composition of each clone. **(l)** Number of active functional programs (FPs) assessed by single-cell FLASH-seq according to clone expansion status. Box plots show the median and interquartile range. One-way ANOVA followed by Tukey’s multiple-comparison test. ****, p-value < 0.0001; **, p-value < 0.01. **(m)** Shannon entropy of functional program (FPs) usage assessed by single-cell FLASH-seq within individual clones as a function of clone size. Pearson correlation coefficient (*R*) is indicated. **(n)** Intra-clonal molecular heterogeneity, quantified as the mean distance of individual cells to the clonal centroid in transcriptomic space (RNA PCA, PCs 1–3; left), H3K4me1 chromatin space (LSI dimensions 2–4; middle) and H3K27me3 chromatin space (LSI dimensions 2–4; right). Clones are grouped by clone size. Box plots show the median and interquartile range. One-way ANOVA followed by Tukey’s multiple-comparison test. **, p-value < 0.01; *, p-value < 0.05.

We next asked whether expanded clones acquired shared molecular features associated with their selective expansion, leveraging our single-cell multi-omic datasets. Although global transcriptomic and epigenomic profiles did not distinguish expanded from smaller clones (**Extended Data Fig. 7a,b**), clone-by-clone differential expression analyses identified a limited set of recurrently upregulated genes (n = 50), including *Vegfa*, *Notch1*, *Parp14*, *Kdm4b* and *Kat2b*, pointing to shared angiogenic and chromatin-remodeling features that might support clone survival and growth (**Fig. 3g**, **Extended Data Fig. 7c-e**). We then examined whether this modest gene-level convergence was mirrored at the level of recurrent functional programs. To do so, we applied non-negative matrix factorization (NMF) to single-cell transcriptomes, as previously described^28–30^. We identified nine recurrent functional programs, together with two programs corresponding to epithelial cell identities (basal- and alveolar-associated programs) (**Fig. 3h**, **Extended Data Fig. 8a-e**). Identified functional programs encompassed multiple hallmarks of adaptation to oncogenic stress, including stress-responsive signaling (AP-1 activation; *Fos*, *Fosb*, *Jun*, and a Nupr1-associated stress response; *Nupr1*^31^, *Cryab, Hspb1,* two heat shock proteins) and microenvironmental interactions (Vegfa-associated angiogenesis through *Ccn1*, inflammatory signaling through *Cxcl1/2* and *Csf3*). Additional programs reflected tissue remodeling (focal adhesion via *Flna/b* and epithelial-to-mesenchymal transition (EMT)) as well as metabolic and genome maintenance (oxidative phosphorylation, lipid metabolism including *Atp9b* and *Scd1*, and DNA replication and repair through *Lig1* and *Rpa3*). Together, these programs recapitulated the transcriptional patterns identified at the population level (**Extended Data Fig. 8c,d**). Nupr1-stress adaptation and EMT programs became progressively enriched in expanded clones, whereas inflammatory, lipid metabolism and genome-maintenance programs were depleted (**Fig. 3i**). Projection onto the pre-tumoural pseudotime further show EMT program activity increasing and genome-maintenance program declining during pre-tumoural evolution (**Fig. 3j and Extended Data Fig. 9d**). Clone size positively correlated with the diversity of functional programs represented within individual clones (R=0.42; **Fig. 3k-m and Extended Data Fig. 9a-c**), indicating that larger clones contain increasingly broad functional repertoires. Expanded clones also displayed significantly greater intra-clonal heterogeneity, both transcriptionally and epigenomically, as measured by dispersion within the corresponding low-dimensional embeddings (**Fig. 3n, Extended Data Fig. 9e-g**). Together, these findings indicate that clonal expansion is associated with only little convergence at the level of individual genes. Instead, independently expanding clones repeatedly acquire similar functional programs while progressively increasing their transcriptional and epigenomic heterogeneity.

We next asked whether the broad functional repertoires of expanding clones reflected the coexistence of distinct specialized cells within clones or the accumulation of multiple functional programs within individual mutant cells (**Fig. 4a**). Mutant cells progressively diverged from wild-type luminal progenitors, as reflected by decreasing cell-to-cell transcriptional similarity (**Fig. 4b**, mean pairwise correlation, 0.61 in wild-type LPs versus 0.41 in late-stage mutant cells; adjusted p-value < 2.0 × 10⁻¹⁶), and consistent with the global diversification observed at the population and clonal level. Individual cells within the same clone spanned a broad range of pre-tumoural pseudotime values, although clones from 5- and 6-month-old mice were globally shifted toward more advanced pseudotime values than those from 2-month-old animals (**Fig. 4c,d**). Ordering cells along pre-tumoural pseudotime further revealed a progressive increase in functional complexity of individual cells: mutant cells at the beginning of the pre-tumoural trajectory typically activated only a limited number of functional programs, with 77% activating zero or one program, whereas mutant cells at the end of the trajectory are multifunctional, with 50% activating two or more programs (**Fig. 4e**, p-value < 5.0 ×10^-3^, χ² test). These findings indicate that individual mutant cells progressively acquire multiple functional programs during pre-tumoural evolution.

**Figure 4.**
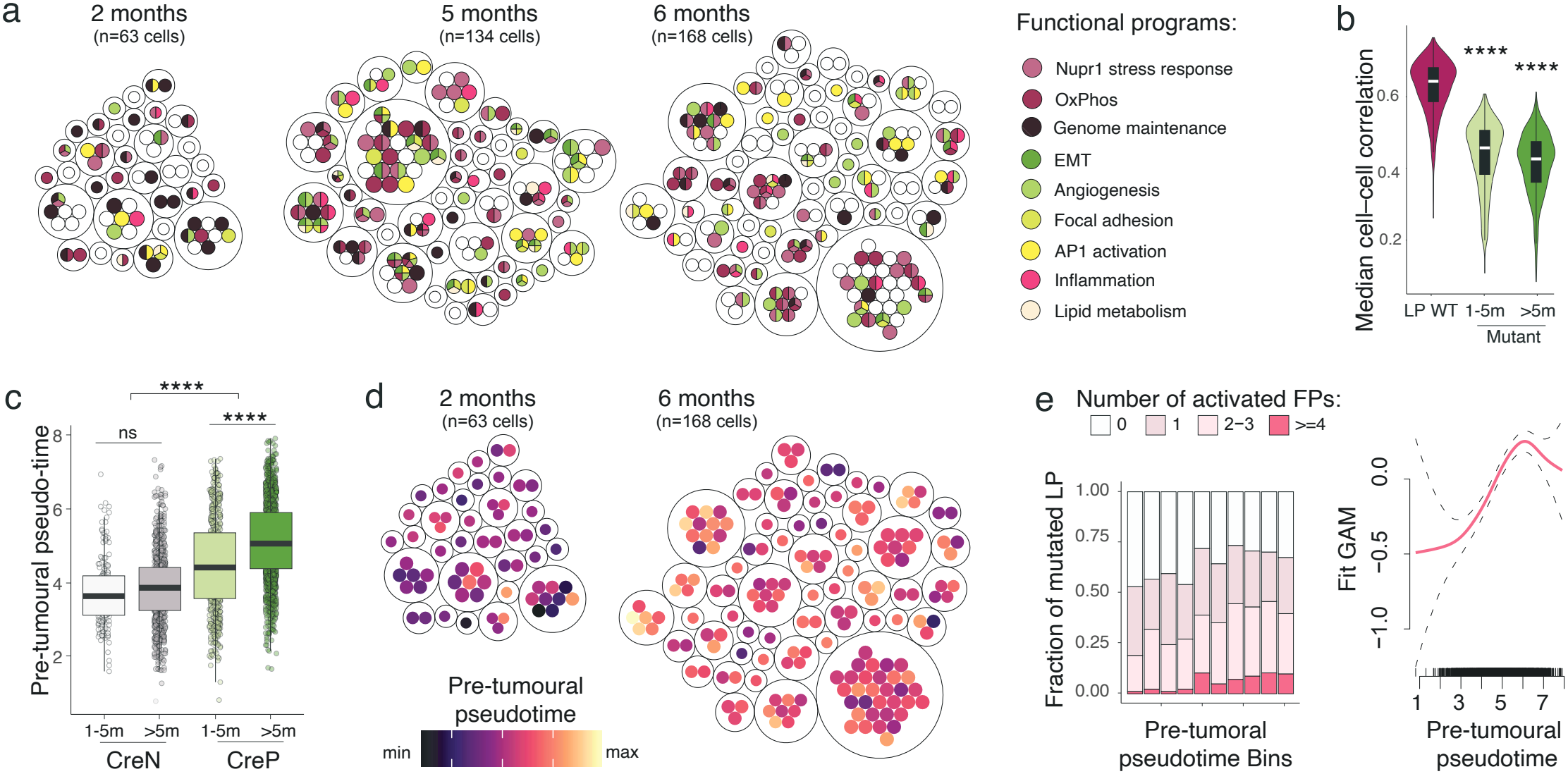
Single-cell analysis reveals progressive acquisition of cellular multifunctionality **(a)** Caviar plot showing the distribution of functional programs (FPs) across individual cells. Pies show the FP composition of each cell, grouped by clone. **(b)** Violin plots showing transcriptomic similarity between cells, quantified as pairwise RNA correlation coefficients. Wild-type luminal progenitor cells from CreN mice are denoted LP WT. One-way ANOVA followed by Tukey’s multiple-comparison test. ****, p-value < 10⁻⁴. **(c)** Distribution of inferred pre-tumoural pseudotime values at the single-cell level, based on minibulk-derived trajectories, according to genotype (CreN, wild-type; CreP, mutant) and mouse age. Box plots show the median and interquartile range. One-way ANOVA followed by Tukey’s multiple-comparison test. ****, p-value < 0.0001 **(d)** Caviar plots showing the distribution of pre-tumoural pseudotime states across individual cells within clones from CreP mice before and after 5 months of age. Colours indicate relative pseudotime progression from early (purple) to advanced (yellow) states. **(e)** Number of functional programs (FPs) simultaneously active per cell as a function of pre-tumoural pseudotime. Cells were grouped into ten pseudotime bins (>50 cells per bin). Solid line, fitted generalized additive model (GAM).

Taken together, these findings indicate that pre-tumoural evolution is driven by progressive diversification within expanding clones rather than by selection of a single dominant molecular state. Although independently expanding clones remain transcriptionally distinct, they repeatedly acquire similar functional programs while progressively increasing the transcriptional and epigenomic heterogeneity of their constituent cells. This diversification is further fueled by the progressive accumulation of multiple functional programs within individual mutant cells.

## Epigenomic relaxation enables access to alternative epithelial identities

Having established that mutant cells progressively diversify their functional states during pre-tumoural evolution, we next asked how this diversification affects epithelial cell identity. Previous studies have reported altered maintenance of epithelial identity in *Brca1*-deficient mammary epithelium^9^. We therefore used matched single-cell transcriptomic, epigenomic and lineage information to reconstruct how alternative epithelial identities emerge during pre-tumoural evolution (**Fig. 5a**).

**Figure 5.**
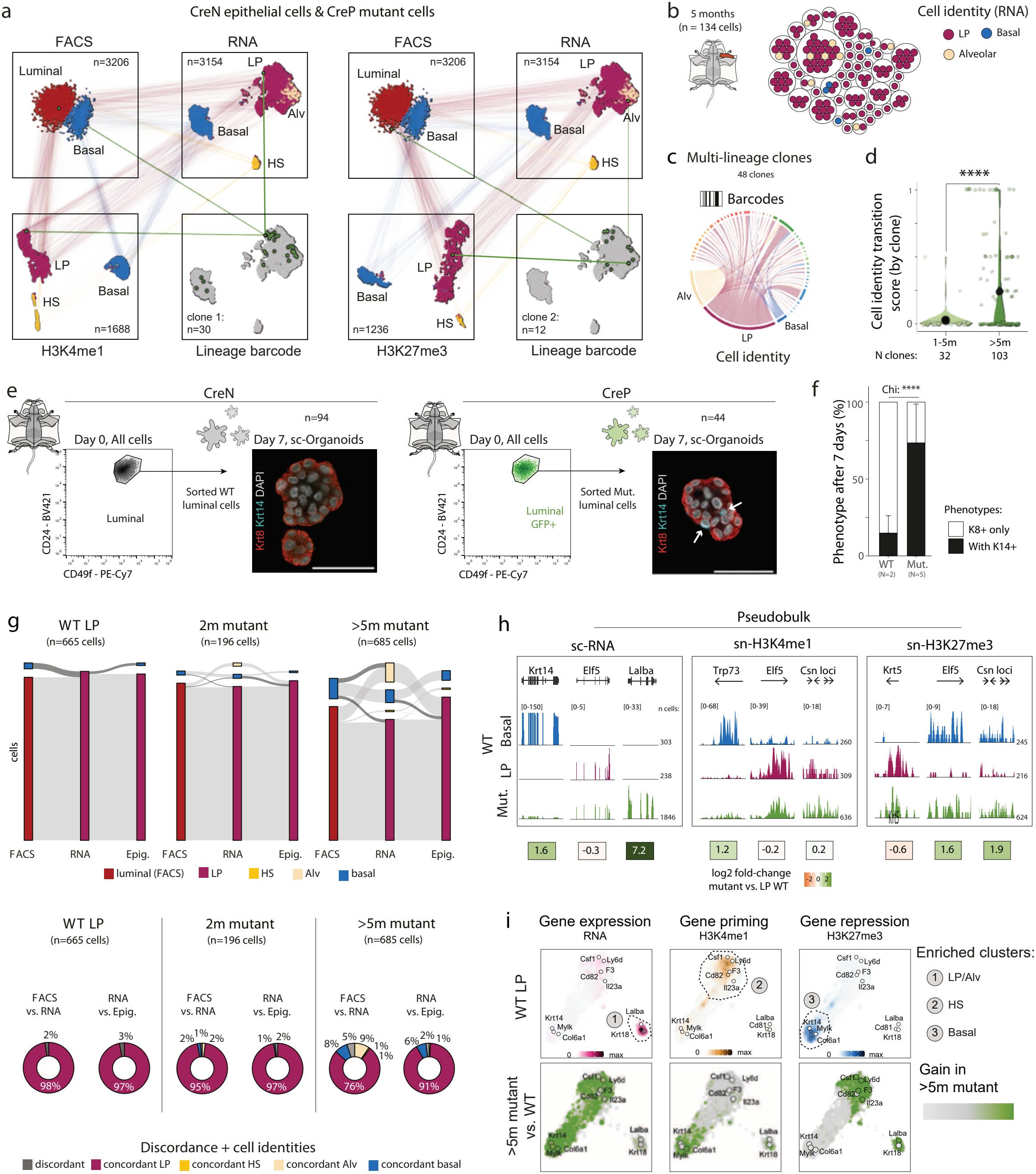
Epigenomic remodelling enables diversification **(a)** Multi-modal OneCell dataset comprising wild-type (WT; cells from CreN mice) and mutant (GFP+ cells from CreP mice) mammary epithelial cells. Cells are coloured according to unsupervised epigenomic or transcriptomic clusters identified independently in each modality, except alveolar cells, which were defined by mutant-specific transcriptomic subclustering, or according to FACS annotations defined using WT gating. Lines connect the same cells across modalities. Only cells passing quality-control thresholds in all modalities are shown. An example of clonal diversity within RNA space is displayed for two clones in which concordance of a single cell across all modalities is highlighted. LP, luminal progenitors; HS, hormone-sensitive cells; Alv, alveolar cells. **(b)** Caviar plot showing the clonal composition of a mammary gland from a 5-month-old CreP mouse. Cells are coloured according to transcriptome-defined epithelial identity. **(c)** Circos plot showing the distribution of transcriptome-defined epithelial identities within multi-lineage mutant clones, highlighting luminal progenitor (LP), basal and alveolar (Alv) lineages. **(d)** Identity-switching score for individual clones, defined as the fraction of cells adopting a non-LP identity within each clone. Scores obtained in clones from young (1-5 months of age) and older (>5 months) are compared with a two-sided *t*-test. ****, p-value < 10⁻⁴. **(e)** Representative organoid-formation assays using CreN luminal cells (left) and CreP mutant luminal (GFP+) cells (right). White arrows highlight two in vitro differentiated keratin14+ (basal-marker) cells derived from mutant luminal cells. Total numbers of analyzed structures are indicated. Krt8, keratin8; krt14, keratin14. Scale bar, 50um. **(f)** Quantification of organoid morphology across two independent CreN (WT, N = 2) and five independent CreP (Mut., N = 5) experiments. **(g)** Identity concordance across WT LP cells (defined by transcriptomic annotation) and mutant cells, stratified by mouse age. Alluvial diagrams show concordance between FACS, transcriptomic and epigenomic assignments. Donut charts summarize the proportions of concordant LP cells, alternative epithelial identities (Alv, HS and basal), and discordant cells. **(h)** Pseudobulk profiles of gene expression, H3K4me1 and H3K27me3 signals at representative identity-associated loci in WT basal cells, WT LP cells and mutant populations, annotated independently in each modality. **(i)** UMAP representation of the genome-wide epigenomic landscape of WT LP cells and its remodelling in mutant cells. Each dot represents a gene. The UMAP was generated from gene expression and gene activity scores (gene body and TSS −5 kb) across WT LP cells. Gene clusters are annotated according to enrichment for basal, HS or LP/Alv gene signatures. Top, overlays show mean gene expression, H3K4me1-derived gene activity and H3K27me3-derived gene repression in WT LP cells. Bottom, gains in alternative epithelial gene programs in late mutant cells, calculated as (late mutant − WT)/(late mutant + WT).

Consistent with our cytometry analyses (**Fig. 2i**), mutant cells progressively diverged from their LP origin. While mutant populations were composed almost exclusively of LP-like cells in young mice samples, mice older than 5 months contained an increasing proportion of alveolar-like (Alv; ∼10%) and basal-like (∼6%) mutant cells (**Extended Data Fig. 10**). Integration of clonal barcode with cell identity annotations demonstrated that these alternative epithelial identities arise within clones originating from mutant LPs (**Fig. 5b,c** and **Extended Data Fig. 11a–d**). Approximately one-third of clones contributed to multiple epithelial identities, with the frequency of multi-fate clones increasing from 6% (2/32 clones) to nearly 40% (40/103) after five months (p-value < 10⁻⁸) (**Fig. 5d**). Notably, no expanded clone consisted entirely of basal or alveolar cells, suggesting that individual clones retain multiple epithelial identities rather than undergoing uniform transitions toward a single alternative identity (**Fig. 5b** and **Extended Data Fig. 11b**). Clone size was not associated with the acquisition of alternative epithelial identities (**Extended Data Fig. 11e, f**), suggesting that epithelial identity transition and clonal expansion are (at least partially) uncoupled processes.

To functionally validate the epithelial identity transitions predicted by lineage tracing, we established clonal organoid cultures from individually sorted mutant luminal cells and compared them with age-matched wild-type controls after 7 days in culture (**Fig. 5e,f** and **Extended Data Fig. 11g-i**). Whereas single wild-type LPs generated predominantly Krt8⁺ luminal organoids, individual mutant LPs frequently gave rise to organoids with both Krt8⁺ and Krt14⁺ cells (‘*With K14*⁺’, p-value < 10⁻¹⁸), demonstrating that a single mutant luminal cell can generate progeny with alternative epithelial identities. These findings provide direct evidence of the plasticity of individual mutant luminal progenitors.

To characterize the intermediate states underlying these identity transitions, we integrated transcriptomic and chromatin profiles from the same cells. A subset of mutant cells displayed discordant cytometric, transcriptomic and epigenomic identities, and the frequency of these transitional states increased during progression (**Fig. 5g**, 6.6% after 5 months versus 3.6% before 5 months and 1.2% in wild-type cells; p-value < 10^-2^). Most discordant cells were classified as basal by flow cytometry while retaining luminal or alveolar transcriptomic and epigenomic features (**Extended Data Fig. 12a-c**), consistent with a gradual acquisition of alternative epithelial features rather than abrupt identity switching. This transition was accompanied by extensive epigenomic rewiring of cell type-specific chromatin landscapes (**Fig. 5h,i and Extended Data Fig. 12d-e**). Luminal regulator genes (*Elf5*, *Lalba*, *Csn* family members) together with inflammatory genes (*Il23a*, *Csf1*) progressively acquired H3K27me3-mediated repression, whereas chromatin at canonical basal genes (*Krt5*, *Trp73* and *Mylk*) became increasingly permissive through loss of H3K27me3 and/or gain of H3K4me1 (**Fig. 5i**). These findings indicate partial erosion of cell type-specific chromatin landscapes and the emergence of hybrid epigenomic states within mutant cells.

Together, these findings provide direct lineage-resolved evidence of cellular plasticity, demonstrating that the descendants of individual mutant luminal progenitors adopt alternative epithelial identities. We propose that relaxation of lineage-specific epigenomic constraints facilitates exploration of alternative epithelial identities.

## Basal differentiation remains incomplete during pre-tumoural evolution

Of the alternative identities explored by mutant LPs, the basal-like trajectory was of particular interest because tumours arising in this model display a lumino-basal phenotype. Basal-like cells emerged during the period of highest tumour incidence and represented one of the most pronounced deviations from the LP state. We therefore asked whether these cells corresponded to fully established basal cells or to basal mimicry (partial acquisition of basal features), and whether acquisition of basal features marked an advanced phase of pre-tumoural evolution.

Consistent with our previous observations, immunofluorescence analyses revealed a progressive loss of Krt8 and partial acquisition of Krt14 in a subset of mutant cells during latency (**Fig. 6a,b**). Many of these cells co-expressed luminal and basal markers and remained confined to the luminal compartment rather than integrating into the basal layer (**Fig. 6c and Extended Data Fig. 13a**), suggesting incomplete epithelial conversion. Likewise, in organoids derived from individual mutant LP cells (**Fig. 5e**), Krt14+ cells frequently displayed abnormal spatial organization, suggesting aberrant rather than physiological basal differentiation (**Fig. 6c**).

**Figure 6.**
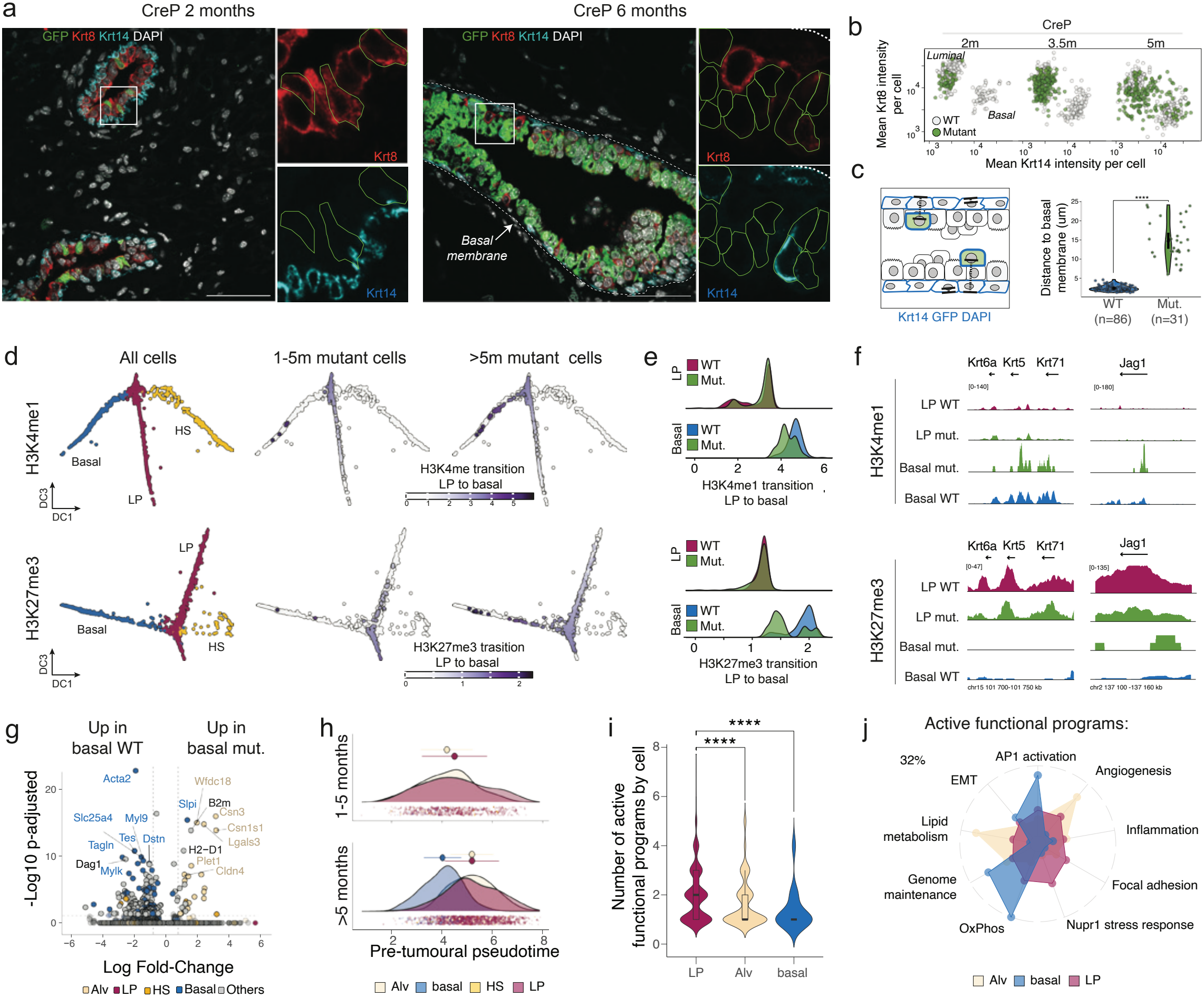
Basal transdifferentiation is an intermediate pre-tumoural state **(a)** Immunofluorescence images of mammary glands from CreP mice of 2- and 6-months of age showing GFP+ pre-tumoural cells (green) co-stained for Krt8 (keratin 8, luminal marker, red) and Krt14 (keratin 14, basal marker, cyan). GFP+ cells are outlined in the higher-magnification views. The basement membrane is indicated by a dotted line. Scale bar, 50 μm. **(b)** Quantification of Krt8 and Krt14 fluorescence intensities at single-cell resolution from three independent mice. Mouse ages are indicated. Each dot represents one cell. GFP+ mutant cells are shown in green and GFP⁻ WT cells in white. Luminal and basal populations of WT cells are annotated. **(c)** Distance of basal cells to the basement membrane in late mammary glands, measured in four mice with at least three fields of view per mouse. Basal WT and mutant cells were defined by Krt14 expression and GFP reporter status, respectively. Distances are expressed in μm. Number of analyzed cells is indicated. Two-sided *t*-test. ****, p-value < 10⁻⁴. **(d)** Diffusion maps constructed from H3K4me1 (top) or H3K27me3 (bottom) profiles of all cells (WT and mutant). Left, cells coloured according to epigenomic cell-type annotations. Middle and right, mutant cells from mice younger (middle) or older (right) than 5 months of age, coloured according to epigenomic pseudotime. **(e)** Density distributions of H3K4me1 (top) or H3K27me3 (bottom) pseudotime values for WT basal cells, mutant basal cells, mutant LP cells and WT LP cells. **(f)** Pseudobulk H3K4me1 (top) and H3K27me3 (bottom) profiles at representative basal-associated loci showing complete epigenomic remodelling (left) or retention of LP-associated epigenomic features (right). **(g)** Differentially expressed genes (DEGs) in mutant basal cells relative to WT basal cells. The top 15 DEGs are highlighted. Colours indicate classical mammary cell types expressing the corresponding gene. **(h)** Pre-tumoural progression scores for individual cells, segregated by cell type defined by transcriptomic annotation, inferred from the pre-tumoural pseudotime trajectory defined in Fig. 2. Mean ± s.d. is indicated. **(i)** Number of functional programs (FPs) simultaneously active per cell according to mutant cell state. Kruskal–Wallis test (p-value < 10⁻⁵) followed by Dunnett’s multiple-comparison test. ****, p-value < 0.0001. **(j)** Radar plots showing the functional composition of each mutant cell state. Dots indicate the fraction of cells associated with each functional programs.

To further characterize the trans-differentiation trajectory of mutant LP cells, we reconstructed the LP-to-basal transition using matched transcriptomic and epigenomic profiles. Chromatin landscapes underwent progressive remodelling during acquisition of basal features (**Fig. 6d** and **Extended Data Fig. 13b**). Before five months of age, mutant epigenomes remained confined within the luminal chromatin landscape. Thereafter, they progressively expanded across the spectrum of basal-like epigenomic states, both at the H3K4me1 and H3K27me3 levels. Nevertheless, reprogramming remained largely incomplete: only a small fraction of mutant cells became indistinguishable from wild-type basal cells, whereas most occupied intermediate epigenomic states not observed in the normal mammary epithelium (**Fig. 6e**).

This incomplete reprogramming was illustrated at epithelial identity-associated loci. Basal genes, including the *Krt6a/Krt5* locus, underwent progressive chromatin priming and transcriptional activation relative to their LP cells of origin, yet key basal regulatory regions, including the Notch ligand *Jag1*, retained H3K27me3-mediated repression (**Fig. 6f**). At the transcriptomic level, mutant basal-like cells appeared closer to wild-type basal cells and did not form a similarly distinct intermediate population (**Extended Data Fig. 13c)**. However, they retained expression of luminal and alveolar genes (*Csn3*, *Lgals3*) while expressing lower levels of canonical basal markers (*Acta2*, *Myl9*, *Myl6* and *Apoe*) (**Fig. 6g**, **Extended Data Fig. 13d,e**). Together, these findings indicate that basal-like cells generated from mutant LPs occupy a stable hybrid luminal–basal state rather than completing basal trans-differentiation.

We next asked whether acquisition of basal-like identity marked the most advanced stages of pre-tumoural evolution. Projection onto the pre-tumoural pseudotime defined in Fig. 2 revealed that mutant basal-like cells localized to earlier pseudotime positions than mutant cells retaining luminal or acquiring alveolar identities (p-value < 10^⁻15^; **Fig. 6h**). Moreover, basal-like cells activated fewer functional programs than other late-stage mutant cells (**Fig. 6i**), with a repertoire largely restricted to genome-maintenance, oxidative phosphorylation (two functional pathways that are less prominent in cells displaying higher pre-tumoural scores) and AP1 activation (**Fig. 6j, Extended Data Fig. 9d**). Thus, despite undergoing substantial reprogramming of epithelial identity, basal-like cells failed to acquire the broad functional repertoires that characterize advanced pre-tumoural cells.

Together, these findings indicate that luminal-to-basal trans-differentiation represents an aberrant but incomplete reprogramming process. Rather than representing the endpoint of pre-tumoural evolution, mutant basal-like cells define an evolutionary side branch characterized by partial epithelial conversion and restricted functional diversification. Basal differentiation therefore appears to constrain, rather than promote, progression toward the most advanced pre-tumoural states.

## Discussion

By reconstructing the prolonged latency period preceding tumour formation, we show that adaptation to oncogenic stress proceeds through progressive non-genetic diversification (**Extended Data Fig. 14**). Combining *in vivo* lineage tracing with ultra-low-input multi-omic profiling enabled us to reconstruct the clonal, transcriptional and epigenomic trajectories of individual *Brca1*/*Trp53*-deficient mammary epithelial cells throughout this otherwise inaccessible period. This approach revealed how mutant luminal progenitors progressively expand their repertoire of cellular states while relaxing constraints on epithelial identity. Notably, by coupling lineage tracing with single-cell molecular profiling, we further provide direct *in vivo* evidence that the descendants of individual mutant cells adopt alternative epithelial identities and occupy distinct functional states. These findings demonstrate cellular plasticity, namely the capacity of a cell to diversify into multiple cellular states, at the level of individual, clonally related cells, beyond the population-level heterogeneity captured by conventional single-cell analyses.

A central finding of this study is that pre-tumoural evolution does not proceed through the progressive selection of a single optimal cell state. Instead, mutant cells diversified continuously at multiple levels. Expanded clones did not converge toward a common transcriptional program; rather, they accumulated increasingly heterogeneous cellular states and displayed greater epigenomic variability. At single-cell resolution, individual cells progressively combined multiple molecular programs, leading to increased cellular multi-functionality. Together, these observations suggest that, rather than selecting a single optimal cellular state early during tumourigenesis, pre-tumoural evolution initially expands the repertoire of cellular states, from which malignant trajectories are subsequently selected. Several of the cellular programs identified here, including hybrid epithelial states and EMT-associated programs, resonate with observations made in pre-tumoural mammary epithelium and in other cancer models^17,32–34^. Our study extends these observations by providing a temporal and clonal perspective on their emergence. By following individual mutant cells and their progeny throughout the latency period, we show that functional diversification accompanies clonal evolution and precedes malignant selection. Similar highly plastic cell states have recently been described in a new mouse model of lung tumourigenesis^33^, where they were proposed to represent transient adaptive states permissive for tumour initiation. Our findings further suggest that such plasticity can be acquired repeatedly and independently by individual clones during pre-tumoural evolution.

Our findings also refine the interpretation of abnormal epithelial identities in Brca1-associated tumourigenesis. Consistent with previous studies^9,11^, we observed the emergence of basal-like and alveolar-like states from mutant LPs and confirmed the intrinsic capacity of mutant luminal cells to undergo aberrant fate transitions. However, acquisition of a basal-like identity was neither associated with the most advanced stages of pre-tumoural evolution nor with increased functional diversification. Mutant basal-like cells remained within the luminal compartment, retained epigenomic memory of their luminal origin, occupied intermediate positions along the pre-tumoural progression trajectory and displayed more restricted functional repertoires than other late-stage mutant cells. These observations suggest that basal differentiation, like the alveolar one, could represent one outcome of the diversification process triggered by oncogenic stress rather than its endpoint. More broadly, our findings suggest that highly multi-functional luminal-derived cells, rather than cells displaying the strongest basal characteristics, may represent the most evolutionary advanced pre-tumoural stages.

Mechanistically, our study identifies progressive epigenomic remodelling as a feature accompanying this diversification process. Mutant cells gradually relaxed identity-associated chromatin constraints while acquiring permissive and repressive chromatin features characteristic of alternative mammary epithelial fates. Rather than undergoing a direct luminal-to-basal conversion, mutant cells passed through a prolonged intermediate phase marked by partial and sometimes discordant molecular identities. This progressive departure from canonical luminal-specific epigenomic states following oncogenic stress likely expands the repertoire of transcriptional programs available to mutant cells^34^. These findings are consistent with recent studies indicating that chromatin accessibility could participate in pre-tumoural evolution by priming premalignant epithelium^17^. Chronic stresses such as inflammation have similarly been shown to induce durable epigenomic alterations that ultimately facilitate tumour initiation^35–37^.

An important limitation of our study is that we did not directly capture the remodelling of the surrounding microenvironment during pre-tumoural evolution. Instead, we prioritized achieving sufficient resolution to reconstruct the clonal architecture of rare mutant cells throughout latency. Nonetheless, our analyses revealed that mutant cells progressively activate multiple transcriptomic programs with the potential to remodel their niche, including inflammatory and pro-angiogenic programs. Recent studies have highlighted the critical role of interactions between mutant and stromal compartments in tumourigenesis; for example, *Cxcl12* was found to mediate shaping of a macrophage-enriched niche by luminal cells in pre-tumoural mammary glands^27^. Concordantly, our findings support the idea that epithelial-intrinsic changes contribute to early microenvironmental remodelling. In particular, the recurrent activation of *Vegfa* in independent expanded clones, together with the emergence of angiogenic transcriptional programs long before overt transformation, suggest that establishment of a permissive microenvironment may begin very early during Brca1-associated tumourigenesis. Future studies integrating lineage-tracing methods with spatial omics, for instance, can address how these epithelial adaptations reshape the pre-tumoural niche and contribute to tumour initiation.

Our data provide a framework to interpret recent reports describing aberrant epithelial populations in histologically normal breast tissue from *BRCA1* mutation carriers. Single-cell studies have identified aberrant mature alveolar-like states^38^ or hybrid basal-luminal cells^16,39,40^. Our results raise the possibility that such states reflect a prolonged phase of adaptation to oncogenic stress associated with progressive epigenomic diversification, rather than discrete steps toward transformation. Overall, our findings support a model in which adaptation to oncogenic stress proceeds through progressive epigenomic remodelling, expansion of the repertoire of cellular states and diversification of cellular trajectories long before overt tumour formation. By resolving the latency period through the reconstruction of trajectories of individual oncogenically perturbed cells, our study defines a previously inaccessible window of pre-tumoural evolution. Determining which of the trajectories identified here ultimately contribute to tumour formation will require complementary lineage-resolved and functional approaches that extend beyond the latency period captured in this study.

## Methods <u>Wet-lab</u>

### Animals

Blg-Cre ; Brca1^fl/fl^ (Brca1^f3–13^) ;Trp53^fl/fl^ (Brca1^f1–10^) mice and DRAG1 mice have been described previously^11,20,21^. The DRAG^fl/fl^; Brca1^fl/fl^; Trp53^fl/fl^ line was generated by crossing DRAG1 mice with Blg-Cre^-/-^ ; Brca1^fl/fl^; Trp53^fl/fl^ animals. Female DRAG^fl/fl^; Brca1^fl/fl^; Trp53^fl/fl^ mice were subsequently crossed with Blg-Cre^+/-^; Brca1^fl/fl^; Trp53^fl/fl^ males to generate Cre-positive (CreP) and Cre-negative (CreN) littermate females on a mixed 129SV/C57BL/6 genetic background.

Female mice were monitored twice weekly for tumour development by palpation. Mammary glands (pairs 2, 3 and 4) were collected from virgin female mice aged 6 weeks to 15 months either individually or pooled depending on the downstream application. Experiments were performed using virgin female mice. All animal procedures were approved by the institutional ethics committee (approval no. 02265.02) and conducted in accordance with European Directive 2010/63/EU.

### Mammary epithelial cell isolation and fluorescence-activated cell sorting

Mammary glands were dissociated by sequential collagenase/hyaluronidase, trypsin and dispase digestion before filtration through 40 μm cell strainers. Cells were stained for 20 min at 4 °C with antibodies against CD45 (BioLegend, 103112), CD31 (BioLegend, 102510), CD24 (BioLegend, 101826) and CD49f (BioLegend, 313622) (Supplementary Method). Mammary epithelial cells were identified as CD45^−^/CD31^−^/CD24^+^/CD49f med/high cells and further separated into GFP^+^ mutant or GFP^−^ control populations according to the experimental design. Depending on the downstream application, epithelial cells were sorted individually or in pools of 1–800 cells directly into lysis buffer for transcriptomic, epigenomic or lineage analyses. Depending on the application, cells were sorted into coated microcentrifuge tubes or directly into 96- or 384-well plates containing lysis buffer.

### Genotyping

Genomic DNA was extracted either from whole mammary glands or from FACS-purified epithelial cells using either DirectPCR lysis reagent or a commercial genomic DNA extraction kit depending on the sample type. Recombination of the Brca1 and Trp53 floxed alleles was assessed by multiplex PCR or quantitative PCR (qPCR), using previously described primers for allele-specific quantification^19^. Relative abundance of unrecombined alleles was calculated by the ΔΔCt method using Rpl38 as a reference gene. Primer sequences and detailed PCR conditions are provided in Supplementary Method.

### Whole-mount immunofluorescence and tissue clearing

Whole-mount mammary glands were processed using an adapted CUBIC tissue-clearing protocol as previously described^41^. Mammary glands were fixed overnight in 4% paraformaldehyde, optically cleared by sequential incubation in CUBIC Reagent 1A, blocked, and immunostained with primary antibodies for four days followed by fluorophore-conjugated secondary antibodies for four days. After DAPI counterstaining and refractive-index matching in CUBIC Reagent 2, whole mounts were imaged using either a Yokogawa CSU-WA spinning-disk confocal microscope (Nikon Eclipse Ti-E) or a Zeiss LSM880 laser-scanning confocal microscope.

### Immunofluorescence on tissue sections

Paraffin-embedded mammary glands and tumours were sectioned and subjected to immunofluorescence staining following antigen retrieval. Sections were incubated with the indicated primary antibodies followed by fluorophore-conjugated secondary antibodies, counterstained with DAPI and imaged using a Zeiss LSM880 laser-scanning confocal microscope. Detailed staining procedures and antibody references are provided in the Supplementary Method.

### Image analysis

Image processing and quantification were performed in Fiji (ImageJ, version 1.0). At least three independent images were acquired per biological replicate. For clone-size quantification, GFP+ areas were segmented using automated thresholding. GFP-positive objects were quantified using the Analyze Particles function with the following parameters: size >15 μm², no upper size limit, circularity 0–1 and inclusion of holes. For quantification of fluorophore intensity in mutant cells, individual GFP^+^ cells were manually delineated using the GFP signal and DAPI-stained nucleus. Mean fluorescence intensity for each marker was measured within the corresponding regions of interest. For distance-to-basal-membrane measurements, the shortest distance between each mutant cell and the outer ductal boundary, defined by wild-type basal cells, was calculated using Fiji-based distance mapping.

### OneCell H3K4me1/H3K27me3 CUT&Tag with paired transcriptome profiling

Joint single-cell transcriptomic and epigenomic profiling was performed using the OneCell workflow^42^. Mammary epithelial cells from nine mice (five CreN and four CreP) were sorted individually into 384-well plates containing a nucleus-preserving lysis buffer. Cytoplasmic RNA and intact nuclei were physically separated within each well, enabling the generation of matched FLASH-seq transcriptomes and single-cell CUT&Tag profiles from the same cell. Joint transcriptomic and epigenomic profiling was performed for six mice (three CreN and three CreP), whereas epigenomic profiling alone was performed for three additional mice (two CreN and one CreP). Cytoplasmic RNA was processed using the FLASH-seq workflow described above. Nuclear pellets were subjected to CUT&Tag using antibodies against H3K4me1 (Cell Signaling Technology, 5326) or H3K27me3 (Cell Signaling Technology, 9733), followed by tagmentation with pA-Tn5 or recombinant Nano-Tn5, library amplification and SPRI bead purification. Libraries were quality-controlled using Qubit High Sensitivity assays and Agilent TapeStation D5000HS before sequencing on Illumina MiSeq or NextSeq2000 platforms (75 bp paired-end reads).

### Full-length single-cell RNA sequencing

Single-cell transcriptomes were generated using an adapted FLASH-seq protocol^43^. Single epithelial cells from pooled mammary glands of four mice (one CreN and three CreP) were sorted into 384-well plates containing FLASH-seq lysis buffer. Following cell lysis, reverse transcription and cDNA amplification were performed in a single reaction (24 PCR cycles). cDNA quality was assessed using Qubit High Sensitivity assays and Agilent TapeStation D5000. Libraries were generated from normalized cDNA using Nextera XT tagmentation, amplified with indexed primers, pooled, purified using SPRI beads (0.9× ratio), and quality-controlled using Qubit High Sensitivity assays and TapeStation D1000. Libraries were sequenced on an Illumina NextSeq2000 platform (100 bp paired-end reads).

### Mini-bulk transcriptome and lineage barcode sequencing

Mini-bulk transcriptomes were generated from pools of 1–800 GFP⁺ mammary epithelial cells (100 cells in median) using an adaptation of the FLASH-seq^43^ workflow. Full-length cDNA was used both for transcriptome library preparation and for targeted amplification of DRAG lineage barcodes from the same samples. Targeted PCR was designed to specifically amplify the variable region of the lineage barcode located between the constant flanking sequence and the TSO–UMI constant region. Transcriptome libraries were prepared by Nextera XT tagmentation, whereas lineage barcode libraries were generated by nested PCR amplification followed by Illumina indexing. Transcriptome libraries were sequenced on an Illumina NextSeq2000 (100 bp paired-end reads), and lineage barcode libraries on an Illumina MiSeq. Primer sequences and PCR conditions are provided in Supplementary Method.

### Bulk lineage barcode sequencing

Genomic DNA was extracted from FACS-purified epithelial cells using DirectPCR Lysis Reagent (Viagen Biotech) supplemented with Proteinase K according to the manufacturer’s recommendations. DRAG lineage barcodes were amplified using a three-step PCR protocol adapted from^21^. The first PCR pre-amplified the barcode region using Phusion High-Fidelity DNA Polymerase (New England Biolabs), followed by SPRI bead purification. A second PCR introduced partial Illumina adapter sequences, and a final indexing PCR incorporated dual Illumina indexes for sample multiplexing. Indexed libraries were pooled in equimolar amounts, purified using SPRI beads (1.2× ratio) and sequenced on an Illumina NovaSeq platform in single-end 130 bp mode. Primer sequences and PCR conditions are provided in Supplementary Method.

### Mammary organoid culture and immunofluorescence

Luminal epithelial cells were isolated by fluorescence-activated cell sorting using the gating strategy described above and embedded in growth factor-reduced Matrigel (1,000 cells per 10 μL domes; three domes per well) in non-treated 8-well Ibidi chambers. Cells were cultured in mouse mammary organoid medium as previously described (ref). Y-27632 (5 μM) was included during the first 3–5 days of culture. Culture medium was replaced every 2–3 days, and organoids were collected for analysis after 7 days. After 7 days of culture, organoids were released from Matrigel using Cell Recovery Solution (Corning), fixed in 4% paraformaldehyde and stained with antibodies against luminal and basal lineage markers. Following incubation with fluorophore-conjugated secondary antibodies and DAPI counterstaining, organoids were mounted and imaged using a Zeiss LSM880 laser-scanning confocal microscope. Cells were scored according to the detection of luminal (Krt8) and basal (Krt14) markers.

## Acknowledgments

We thank the Cytometry, NGS, PICT and Animal Facilities of Institut Curie. We thank all members of the Vallot lab for scientific discussions.

## Funding

This work was supported by a grant La Ligue contre le Cancer LNCC AAPEA (to LP), ANR grant metaniche (to LP), a starting ERC grant #948528-ChromTrace, a consolidator ERC grant #101170136-IGNITION from the H2020 program (to CV), by Fondation Bettencourt Schueller (to CV), by the SiRIC-Curie program SiRIC Grant #INCa-DGOS- 4654 (to CV).

---

**Extended Data Figure 1.**
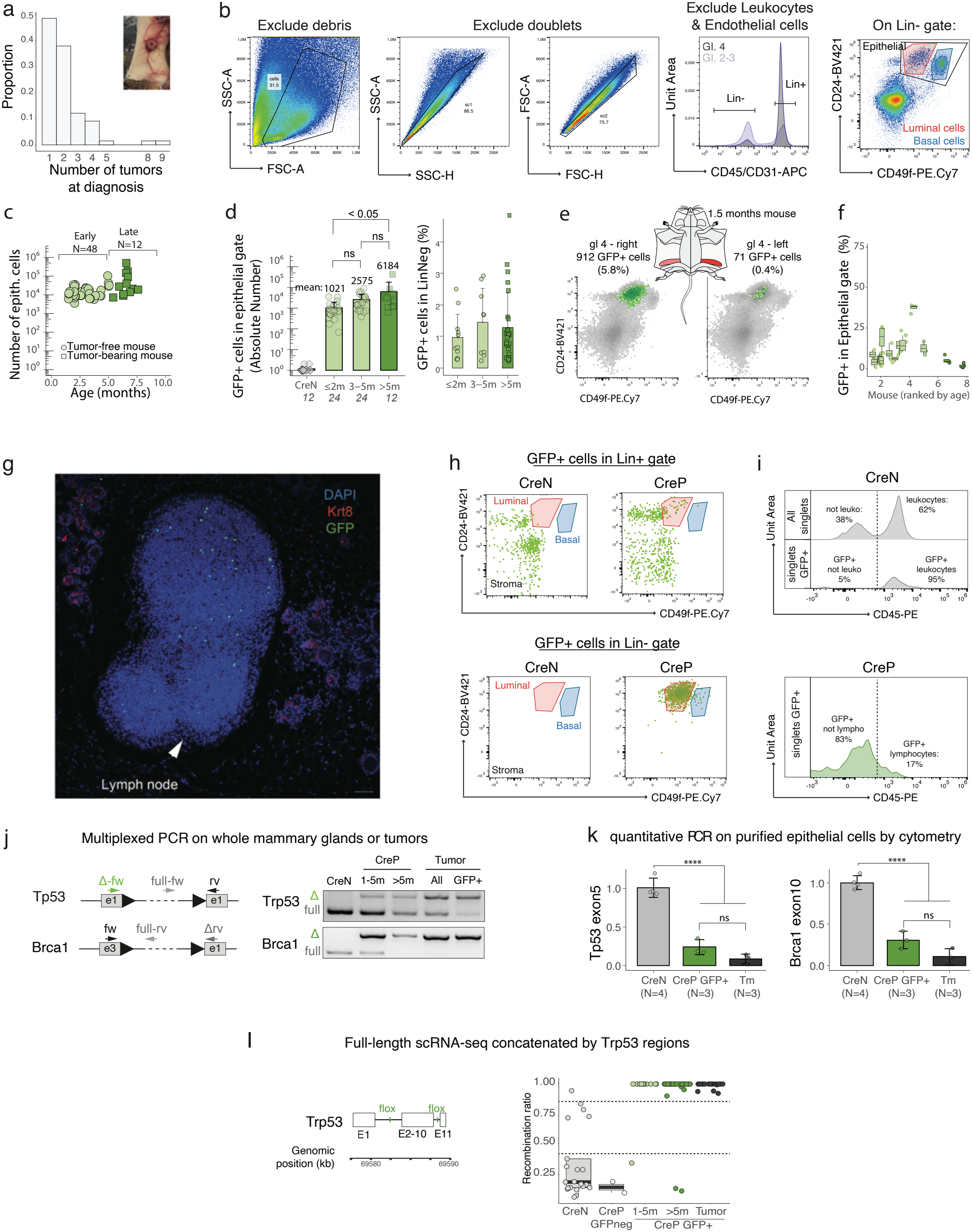
Related to the mouse model **(a)** Number of tumours detected per mouse following macroscopic inspection of all ten mammary glands at the time of first tumour detection (*n* = 60 mice). **(b)** Flow cytometry gating strategy from dissociated mammary glands. Sequential gating excludes debris, doublets and “lineage” (Lin+) non-epithelial cells (CD45⁺/CD31⁺ leukocytes and endothelial cells, distributions from two distinct mammary glands [Gl.] are shown), enabling identification of luminal and basal epithelial populations. **(c)** Total number of epithelial cells detected by flow cytometry following dissociation and analysis of pre-tumoural mammary glands. Each dot represents one mammary gland. Sixty mammary gland samples from 22 CreP mice were profiled. Mean number of epithelial cells per gland, 31,268. **(d)** Left: number of epithelial GFP+ cells detected per mouse by flow cytometry; Right: fraction of GFP+ cells in the lineage-negative (LinNeg), as defined in (b). Epithelial cells were defined as cells within the luminal or basal gates shown in (b). Data are grouped by mouse age; mean GFP+ cell number and numbers of biological replicates per group are indicated. One-way ANOVA followed by Tukey’s multiple-comparison test. **(e)** Representative intra-animal variability in the proportion of epithelial GFP+ cells among all recorded cells from two individual mammary glands. **(f)** Proportion of epithelial GFP+ cells among all recorded epithelial cells. Each dot represents one mammary gland; Box plots show the median and interquartile range and summarize variability between glands within individual mice. **(g)** Immunofluorescence image of a mammary gland from a CreN control mouse showing a lymph node containing isolated GFP+ cells. Krt8, red; DAPI, blue. **(h)** Flow cytometry analysis of GFP expression in dissociated mammary glands from CreN and pre-tumoural CreP mice. Low-level reporter leakage is detected in CreN mice and in a small subset of CD45+/CD31+ cells in CreP mice. **(i)** Flow cytometry analysis of dissociated mammary glands from CreN and CreP mice stained for the leukocyte marker CD45. In CreN mice, all GFP⁺ cells are CD45⁺, indicating a leukocyte origin. In CreP mice, the majority of GFP+ cells are CD45-, consistent with an epithelial identity. **(j)** Multiplex PCR detection of recombined (Δ) and unrecombined alleles of *Brca1* and *Trp53* in genomic DNA from CreN and CreP mammary glands at different ages and from a tumour sample. **(k)** qPCR quantification of unrecombined *Brca1* and *Trp53* alleles in genomic DNA. **(l)** Ratio of aggregated signal computed as illustrated in the schematic and calculated as (E1 + E11)/total *Trp53* counts. Thresholds were defined using CreN cells to estimate background signal, and individual cells were classified accordingly. Box plots show the median and interquartile range.

**Extended Data Figure 2.**
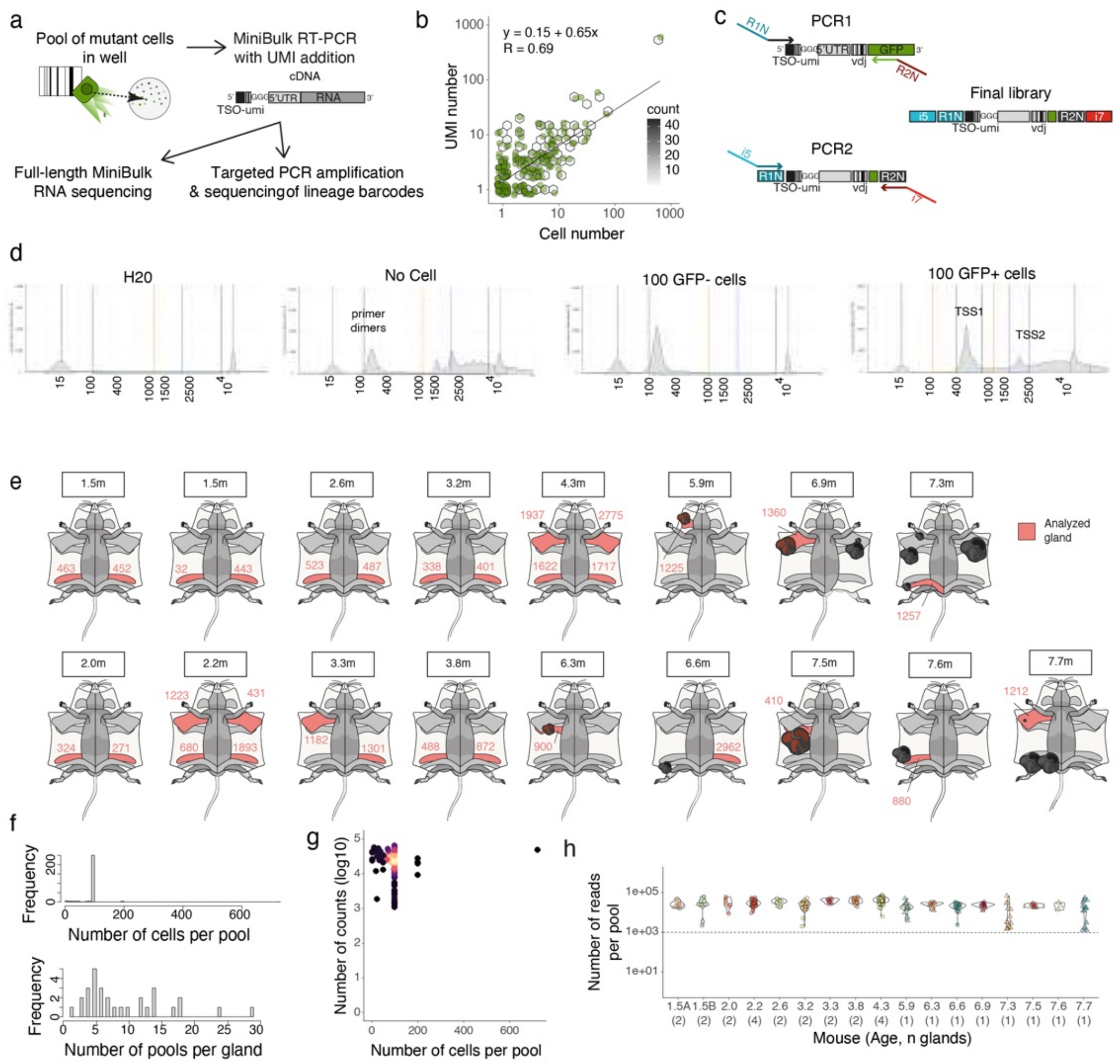
Related to mini-bulk QC **(a)** Schematic overview of the mini-bulk workflow enabling simultaneous full-length transcriptome sequencing and lineage barcode recovery from small pools of mutant cells. **(b)** Calibration of barcode quantification using FLASH-seq single-cell data. Th––e number of cells carrying a given barcode (ground truth) is plotted against the corresponding number of barcode-associated UMIs. **(c)** PCR strategy for targeted amplification of lineage barcodes from FLASH-seq cDNA. **(d)** Representative TapeStation (D5000 High Sensitivity) profiles of final barcode libraries. Negative controls included PCR negative controls, empty FACS sorts and pools of 100 GFP- cells. A representative library generated from 100 GFP+ cells is shown on the right. **(e)** Cohort design showing the anatomical locations of tumour, juxta-tumoural and tumour-free mammary gland samples. Mouse ages (months) are indicated in boxes. Total numbers of sorted cells are shown in black (tumours) or pink (tumour-free and juxta-tumoural mammary glands). **(f)** Distribution of the number of cells per mini-bulk library (top) and the number of mini-bulk libraries generated per mammary gland (bottom). **(g)** Relationship between pool size and transcriptomic data quality. Each point represents one mini-bulk library. **(h)** Number of sequencing reads obtained per mini-bulk library, grouped by mouse ordered by age (indicated in months). The number of mammary glands analysed for each mouse (n glands) is indicated between brackets.

**Extended Data Figure 3.**
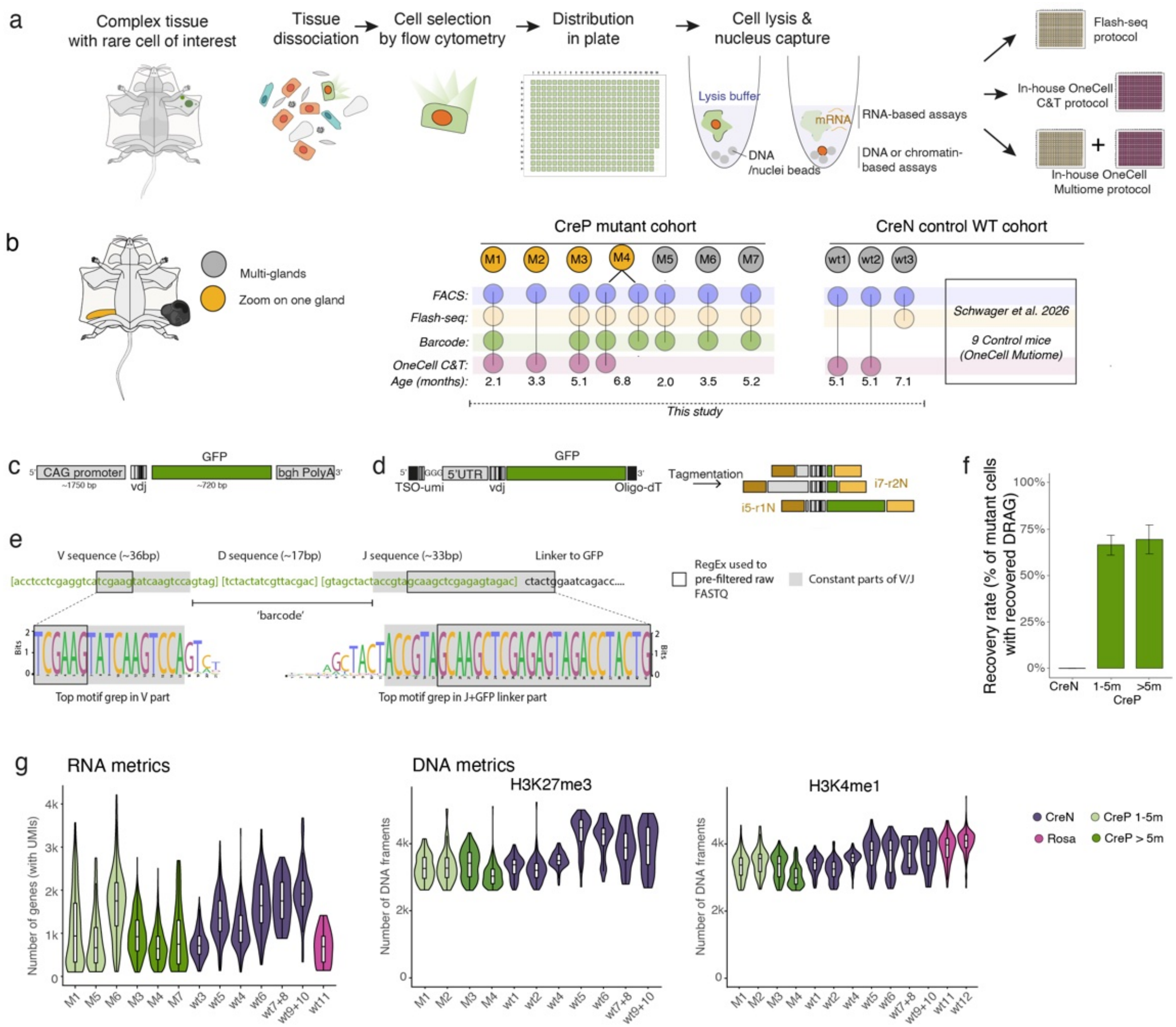
Related to single-cell omics QC **(a)** Overview of the single-cell multi-omic technologies used in this study. **(b)** Experimental design of the single-cell cohort. CreN, Cre-negative controls; CreP, Cre-positive mice; CT, CUT&Tag; Barcode, lineage-tracing system. Vertical connectors indicate matched measurements generated from the same cells using the OneCell multi-omic workflow. **(c)** Schematic representation of the DRAG lineage-tracing locus following Cre-mediated recombination. The construct comprises a CAG promoter, a synthetic V(D)J cassette and a GFP reporter followed by a bovine growth hormone polyadenylation signal (polyA). Rag1/2- and TdT-mediated recombination generates highly diverse lineage barcodes through insertion, deletion and inversion events at the V–D and D–J junctions. **(d)** Structure of FLASH-seq-derived cDNA and barcode libraries. Top, reverse-transcribed cDNA generated during the FLASH-seq protocol, with or without paired CUT&Tag profiling (see Methods). Bottom, organisation of the final sequencing library containing the V(D)J barcode sequence. TSO-UMI, template-switching oligonucleotide carrying a unique molecular identifier (UMI); i5-r1N and i7-r2N, sequencing adapters containing read-specific indices. **(e)** Barcode extraction strategy. Top, organisation of the unrecombined V(D)J cassette and regular-expression (RegEx) filters used during processing. Reads containing both conserved V and J–GFP regions were first selected. Bottom, sequence logos of enriched motifs identified after filtering. Conserved V and J–GFP sequences were subsequently used to define the variable barcode region recovered for downstream analyses. **(f)** Barcode capture efficiency from full-length RNA-sequencing data using poly(A)-based mRNA amplification. **(g)** Quality-control metrics for RNA, H3K4me1 and H3K27me3 profiling in mammary epithelial cells across mice. Rosa corresponds to an independent mouse strain, lacking oncogenic mutation and included as an additional control.

**Extended Data Figure 4.**
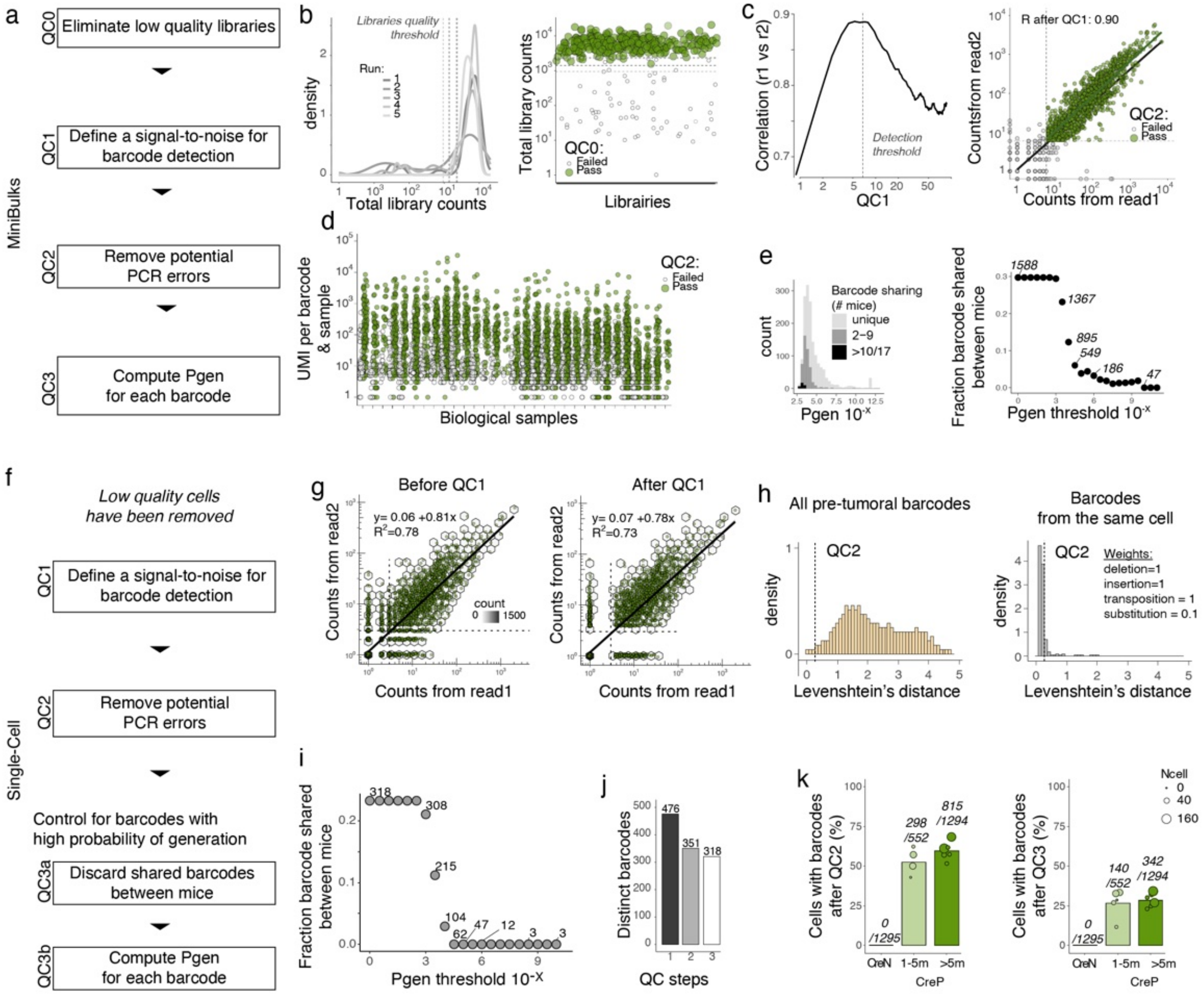
Related to lineage barcode QCs **(a)** Computational workflow for generation of high-confidence lineage barcodes at 100-pool mutant cell population resolution, from mini-bulk targeted libraries. Successive quality-control (QC) steps remove low-confidence and artifactual barcode calls. **(b)** Definition of the library-quality threshold (QC0). Left, distribution of library profiles across sequencing runs; the threshold was defined as the first local minimum preceding the main peak. Right, total barcode read counts per mini-bulk library. **(c)** Definition of the barcode-detection threshold (QC1). Left, Pearson correlation between technical replicates as a function of the minimum barcode-count threshold; the threshold maximizing replicate concordance was retained. Right, barcode counts detected in technical replicates before (grey) and after (green) QC1 filtering. **(d)** Number of unique barcode-associated UMIs detected per sample before (grey) and after (green) barcode merging based on sequence similarity (QC2). **(e)** Barcode-generation probability analysis (QC3). Left, distribution of barcode-generation probabilities (*P*gen) estimated using the model described in Methods. Right, proportion of barcodes shared across mice as a function of the *P*gen threshold. **(f)** Computational workflow for identification of high-confidence lineage barcodes at single-cell resolution. Successive quality-control (QC) steps remove low-confidence and artifactual barcode calls. **(g)** Correlation of barcode counts between read 1 and read 2 before (left) and after (right) QC1 filtering. **(h)** Distribution of Levenshtein distances between barcode sequences. Left, all barcodes detected in pre-tumoural samples. Right, barcode pairs detected within the same cell after QC1. Distance weights were chosen to distinguish substitutions (predominantly PCR or sequencing errors) from insertions, deletions and transpositions generated by Rag1/2- and TdT-mediated diversification. The dotted line indicates the QC2 threshold used for barcode merging. **(i)** Fraction of barcodes shared between mice as a function of the *P*gen threshold. *P*gen values were estimated using the probabilistic model described in Methods (*n* = 6 mice). **(j)** Number of distinct barcodes identified across epithelial cells following each successive QC step. **(k)** Proportion of cells assigned to a lineage barcode after each QCs.

**Extended Data Figure 5.**
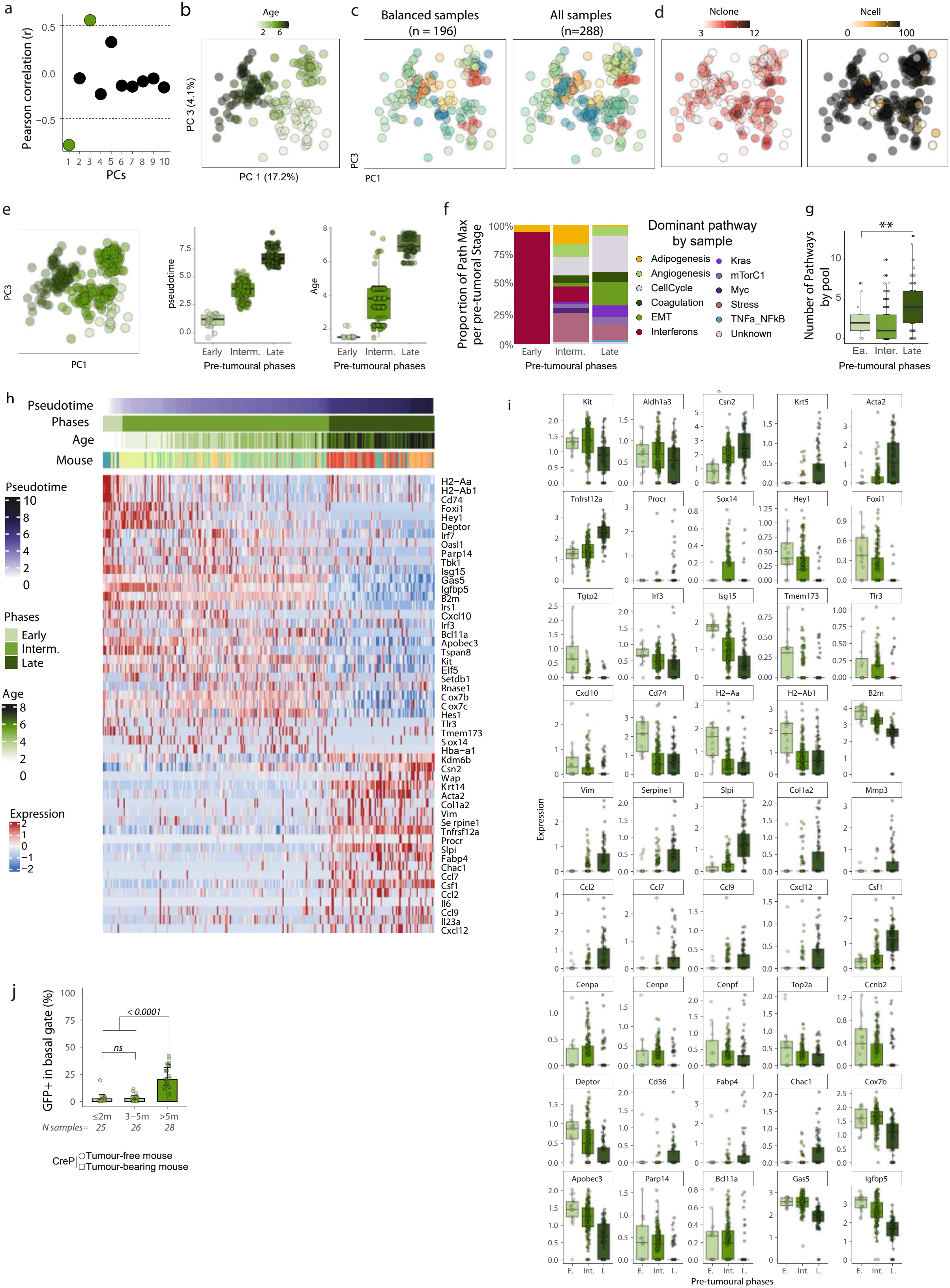
Related to mini-bulk analysis **(a)** Pearson correlation coefficients between chronological age and the first ten principal components derived from the mini-bulk transcriptomic dataset. Principal components significantly associated with age (PC1 and PC3) were used to reconstruct pre-tumoural pseudotime. **(b)** Principal component analysis (PCA) of the balanced mini-bulk dataset, so that each gland is represented by the median number of samples per gland (n=12) (see Methods). PC1 and PC3 are shown, as both significantly correlate with age and capture the major axis of pre-tumoural progression. Each point represents one mini-bulk sample. Samples are coloured by age. **(c)** PCA of the balanced dataset (left; n = 196 mini-bulk samples) and projection of the complete dataset onto the same embedding (right; n = 288 samples). Samples are coloured by mouse **(d)** Distribution of the number of recovered clones (left) and cells per mini-bulk sample (right), showing that pseudotime is not driven by technical differences in sampling depth or clonal composition. **(e)** Definition of the Early, Intermediate and Late pre-tumoural phases based on pseudotime values. Left, sample distribution in PCA space coloured by phase. Middle, distribution of pseudotime values across defined pre-tumoural stages. Right, distributions of chronological age across stages. Box plots show the median and interquartile range. **(f)** Relative abundance of dominant pathways across early, intermediate and late pre-tumoural phases. **(g)** Number of active pathways detected per mini-bulk sample across pre-tumoural phases. Active pathways were defined as pathway scores exceeding the cohort-wide mean + 1 s.d. Box plots show the median and interquartile range. One-way ANOVA followed by Tukey’s multiple-comparison test. **(h)** Heatmap of genes significantly associated with pre-tumoural progression. Samples are ordered according to pseudotime (pseudoT) and annotated by pre-tumoural phase (‘Cluster’ from PCA), age, tumour-bearing status and mouse identity. Gene expression values are centered and scaled by gene. **(i)** Expression of representative genes illustrating the sequential pathway activation associated with pre-tumoural phases, including interferon signaling, epithelial identity, metabolic adaptation and epithelial-to-mesenchymal transition. Box plots show the median and interquartile range. **(j)** Summary of the data shown in Fig. 2i,j. One-way ANOVA followed by Tukey’s multiple-comparison test. Seventy-nine mammary gland samples from 38 CreP mice were profiled.

**Extended Data Figure 6.**
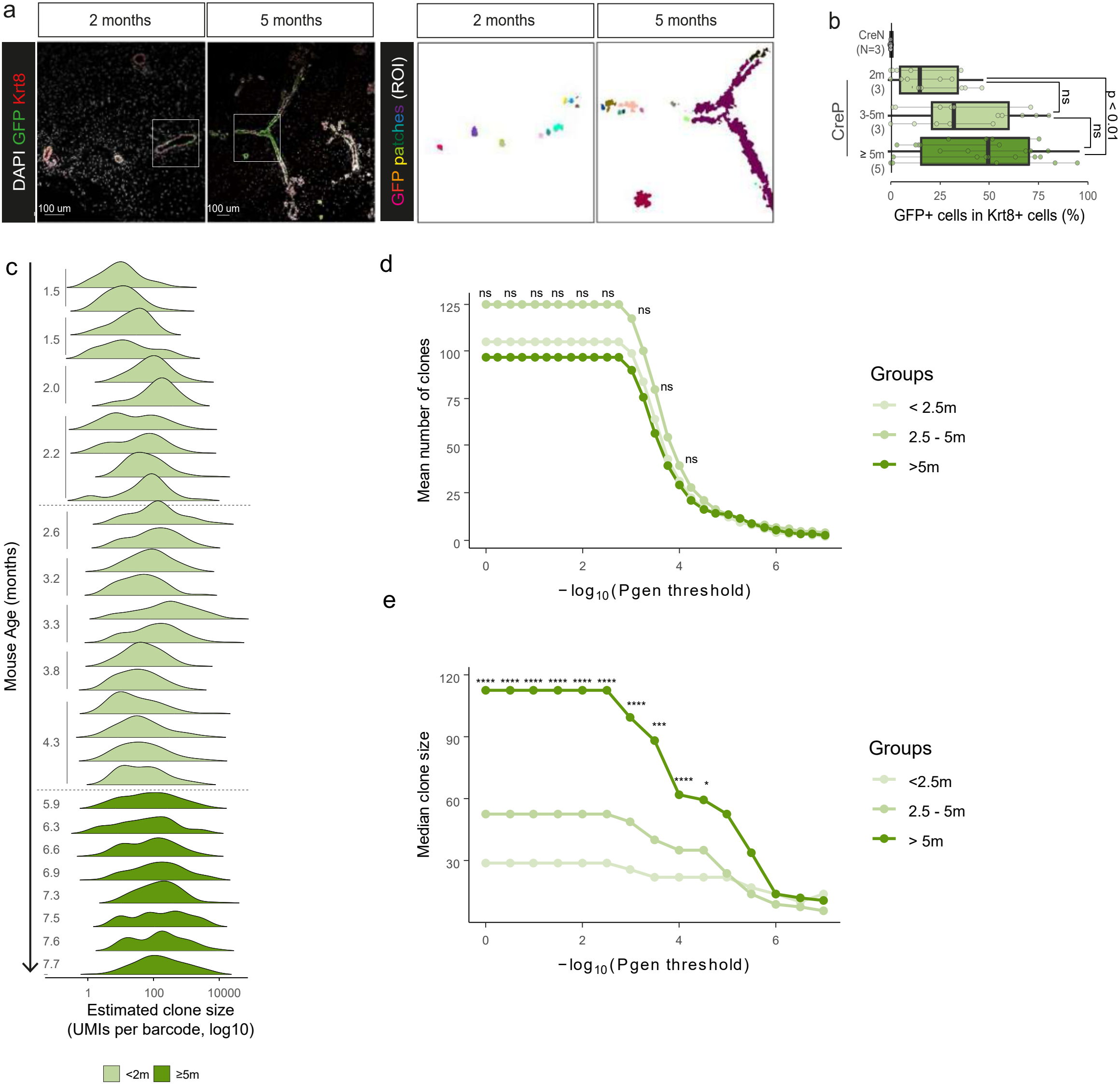
Related to clonal dynamics **(a)** Left, immunofluorescence images showing the spatial distribution of GFP+ cells in pre-tumoural mammary glands from CreP mice before and after five months of age. Right, representative example of automated GFP+ area detection in the region highlighted by the white square (threshold, auto; size, 15 μm to infinity; circularity, 0–1). **(b)** Fraction of GFP+ cells among Krt8⁺ luminal cells at different time points, quantified by immunofluorescence. Each point represents one microscopic field (40×). At least three independent regions were analysed per mouse (selected solely on the basis of Krt8 staining). The total number of mice analysed per condition is indicated. A total of 6,690 Krt8⁺ cells were analysed. Box plots show the median and interquartile range. One-way ANOVA followed by Tukey’s multiple-comparison test. **(c)** Clone size distribution determined by quantitative detection of lineage barcodes by mini-bulk sequencing, shown for each sample according to mouse age. **(d)** Mean number of clones in mini-bulk dataset as a function of barcode-generation probability (Pgen) threshold, evaluated across different mouse ages. Statistical significance was assessed by ANOVA. **(e)** Median clone size in mini-bulk dataset as a function of barcode-generation probability (Pgen) threshold, evaluated across different mouse ages. Statistical significance was assessed by ANOVA. ****, p-value < 0.0001; ***, p-value < 0.001; *, p-value < 0.05.

**Extended Data Figure 7.**
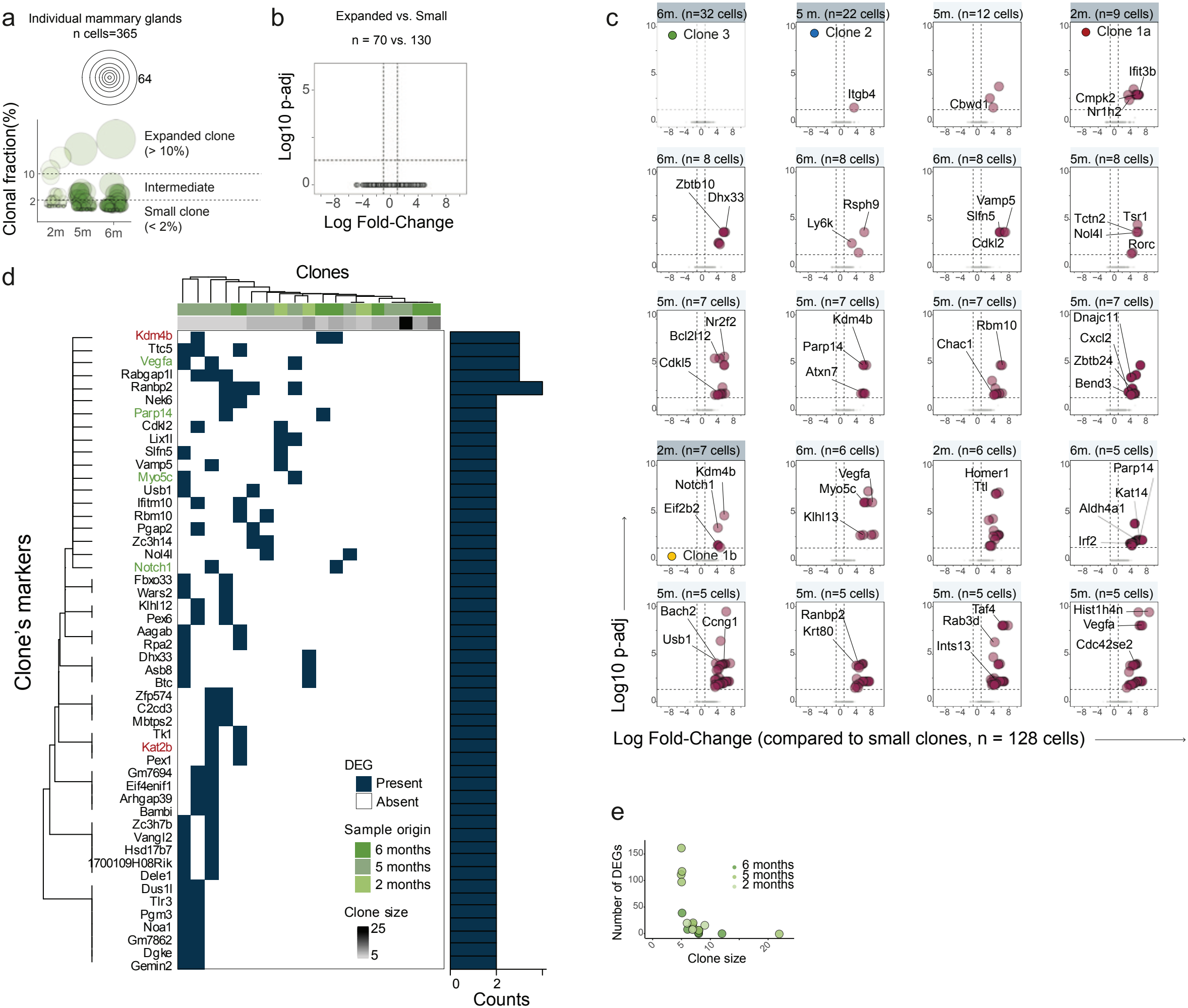
Related to markers of clonal expansion in multi-omic single-cell dataset **(a)** Clonal fraction (y-axis, number of cells per clones divided by the total number of analyzed cells in the corresponding mammary gland) of individual clones in three mammary glands from three independent mice ordered by age (x-axis). Thresholds of clonal fraction used to define clone-size categories are indicated. **(b)** Volcano plot showing differential gene expression between expanded clones (4 clones, n = 60 cells) and small clones (101 clones, n = 128 cells). **(c)** Volcano plots summarizing differential gene expression analyses for each clone-size category. Clone sizes are indicated, and representative upregulated markers are highlighted. Clones “1a”, “1b”, “2”, and “3” correspond to clones’ labels in Extended Figure 9e. **(d)** Heatmap showing upregulated markers shared across at least two independent clones. Epigenomic regulators are shown in red, and selected markers of interest, in green. **(e)** Number of differentially expressed genes (DEGs) as a function of clone size, showing a progressive decrease with increasing clone size.

**Extended Data Figure 8.**
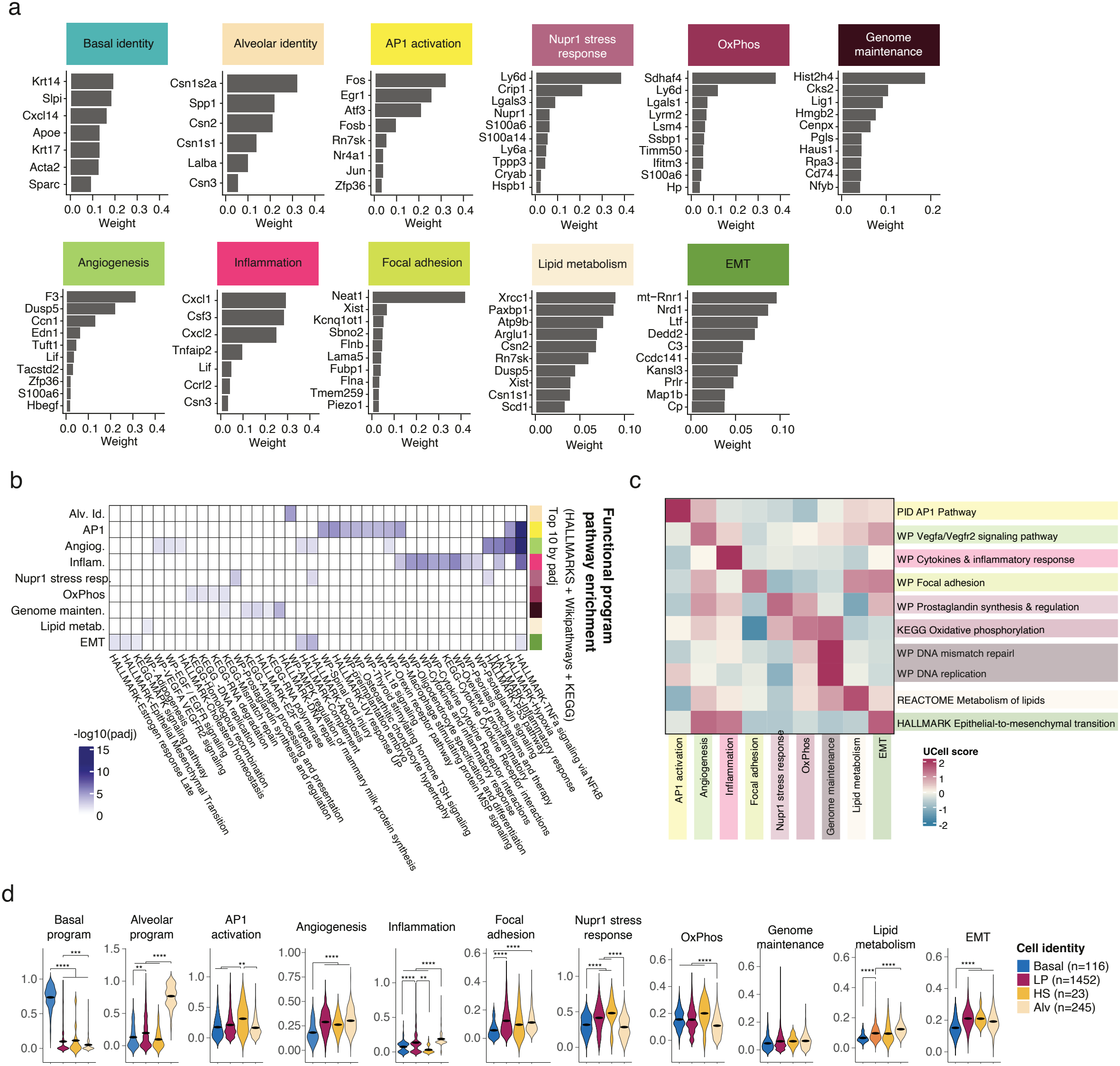
Related to the identification of functional programs by non-negative matrix factorization for single-cell RNA-seq datasets **(a)** Bar plots showing the top ten genes defining each functional program (FP) together with their corresponding weights. **(b)** Heatmap showing adjusted p-values for pathway-enrichment analyses performed using the gene sets defining each functional program. **(c)** Heatmap showing selected significantly enriched pathways for each functional program. **(d)** Functional program scores across epithelial identities defined by transcriptomic annotation. Number of cells in each group is indicated. One-way ANOVA followed by Tukey’s multiple-comparison test. ****, p-value < 0.0001; ***, p-value < 0.001; **, p-value < 0.01.

**Extended Data Figure 9.**
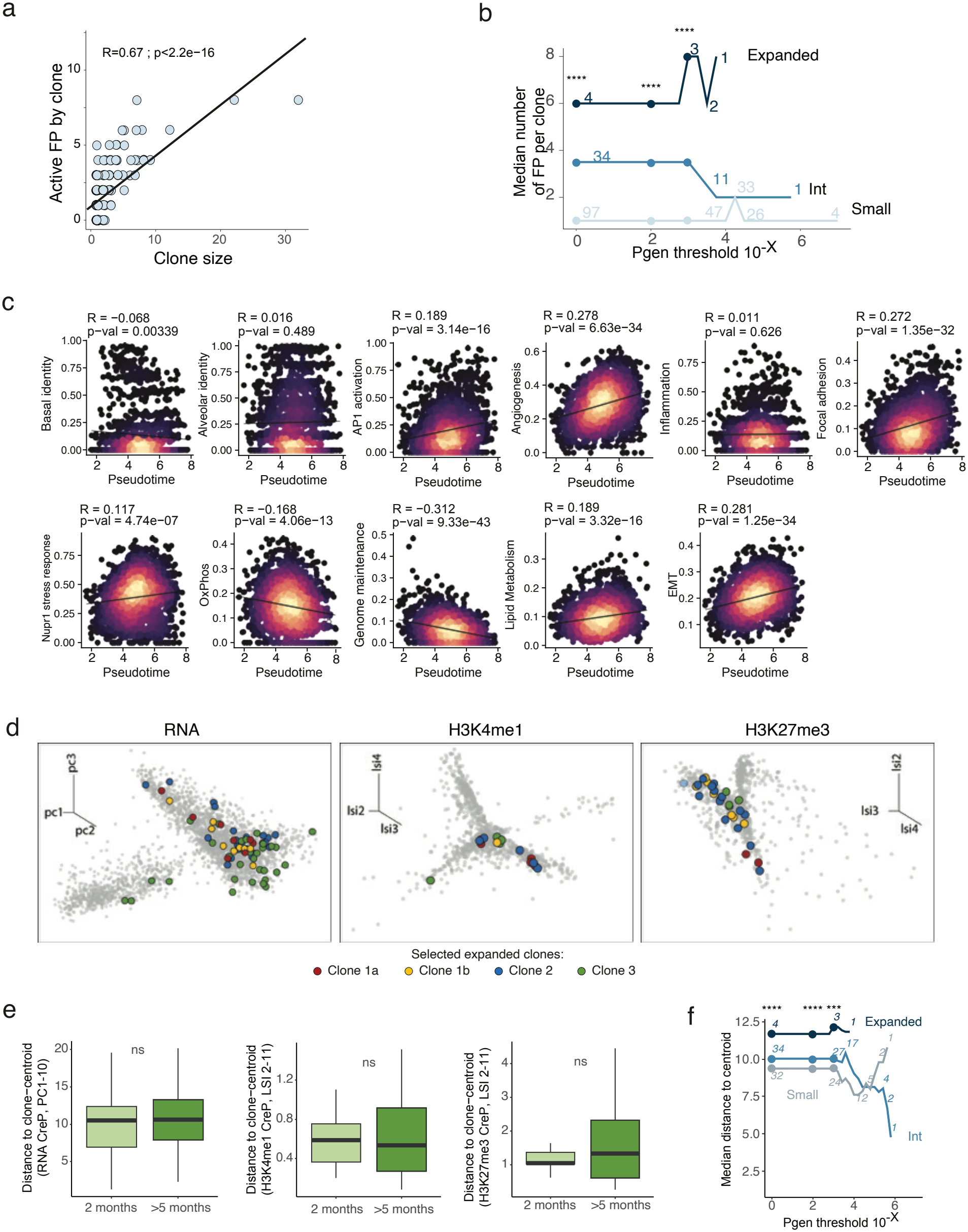
Related to intra-clonal heterogeneity assessed by single-cell RNA-seq **(a)** Correlation between number of active functional programs (FPs) and clone size. **(b)** Median number of active functional programs (FPs) as a function of barcode-generation probability (Pgen) threshold evaluated across different clone sizes. Statistical significance was assessed by ANOVA. ****, p-value < 0.0001. **(c)** Correlation between functional program scores and inferred pre-tumoural pseudotime (see Methods). **(d)** PCA (left) and LSI projections (middle and right) showing the distribution of four individual clones (as labelled in Extended Figure 7c) and their intra-clonal dispersion in transcriptomic and epigenomic spaces, respectively. **(e)** Intra-clonal dispersion in transcriptomic space (RNA PCA, PCs 1–10 left), H3K4me1 chromatin space (LSI dimensions 2–11; middle) and H3K27me3 chromatin space (LSI dimensions 2–11 right), quantified as the mean distance of each cell to its clonal centroid. Data are grouped by sample age. Box plots show the median and interquartile range. One-way ANOVA followed by Tukey’s multiple-comparison test. **(f)** Median intra-clonal dispersion in transcriptomic space as a function of barcode-generation probability (Pgen) threshold evaluated across different clone sizes. Statistical significance was assessed by ANOVA. ****, p-value < 0.0001; ***, p-value < 0.001.

**Extended Data Figure 10.**
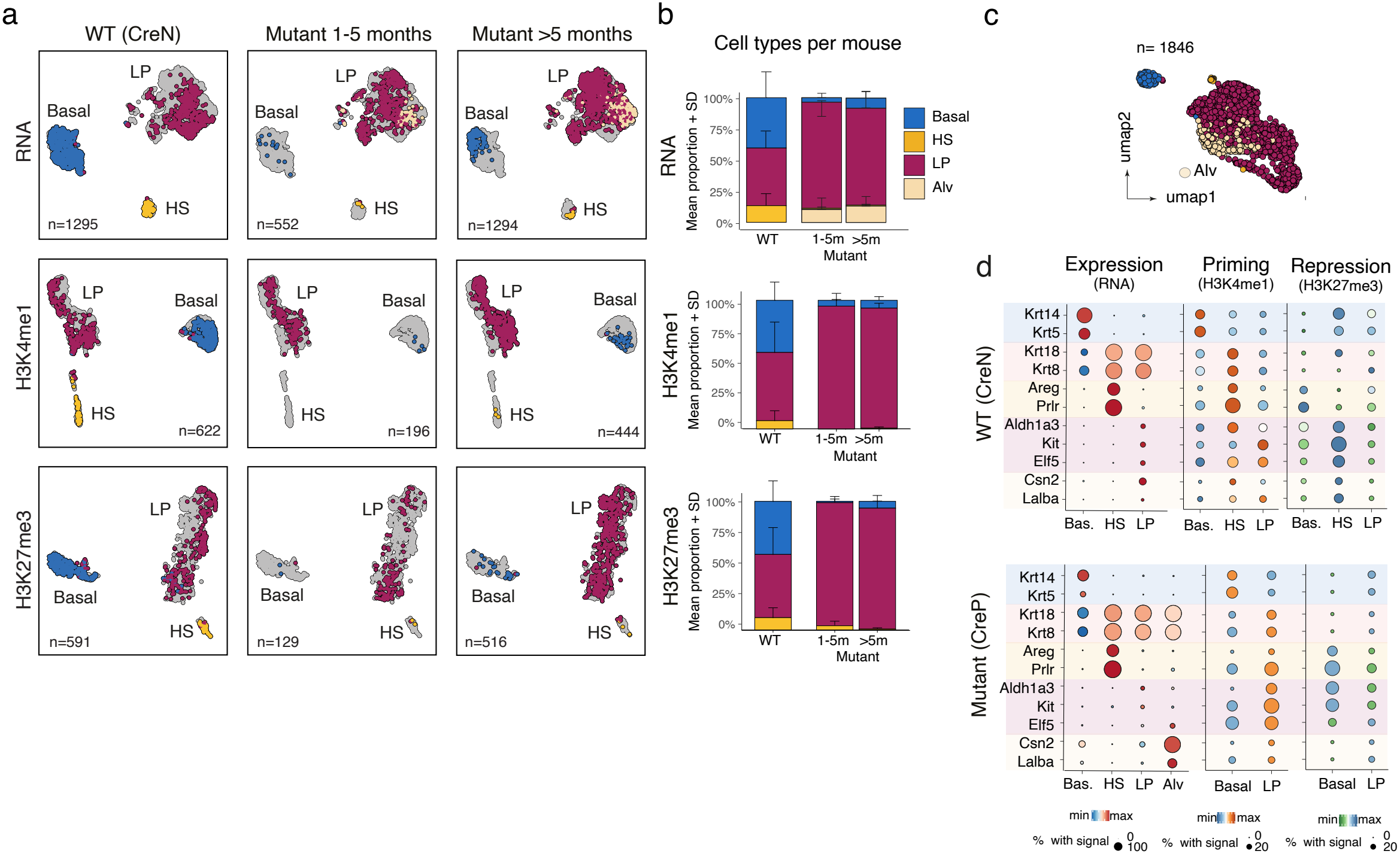
Related to single-cell multi-omic annotations **(a)** UMAP representations of WT (CreN) and mutant cells from CreP mice before and after 5 months of age, profiled by RNA, H3K4me1 and H3K27me3. Cells are coloured according to epithelial identity (luminal, LP, basal and HS/Alv) according to each modality. **(b)** Proportion of each cell state across conditions and modalities. Whiskers represent SD. **(c)** UMAP representation of the subset of mutant GFP+ cells profiled by RNA. Cells are coloured according to epithelial identity (luminal, LP, basal and HS/Alv). **(d)** Dot plots showing epithelial gene expression, inferred gene activity (H3K4me1) and inferred gene repression (H3K27me3) across basal, HS, LP and alveolar populations in CreN and CreP mice. Dot size indicates the fraction of cells with detectable signal; colour indicates the mean scaled value.

**Extended Data Figure 11.**
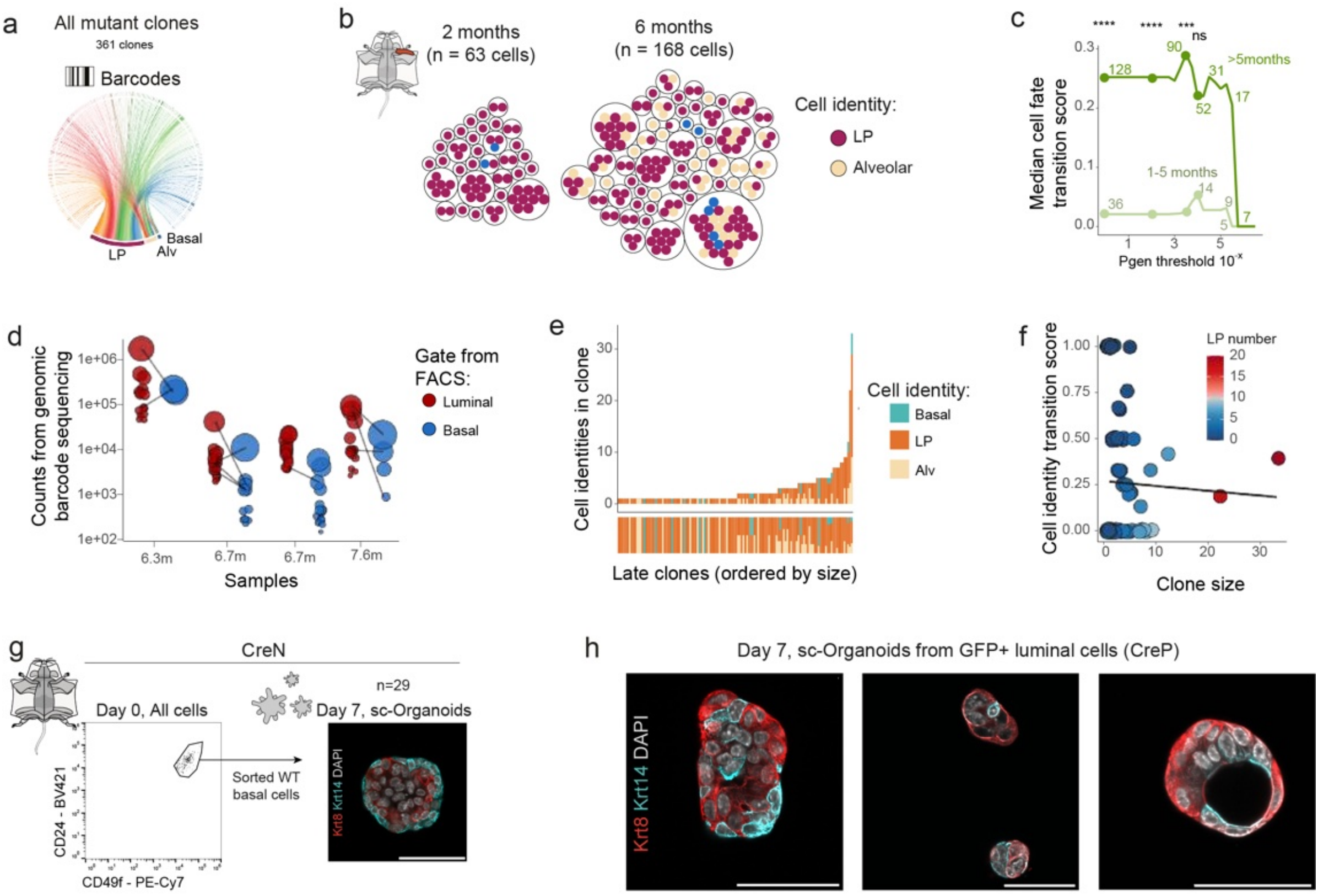
Related to clonal epithelial identity switch **(a)** Circos plot showing the distribution of transcriptome-defined epithelial identities across all mutant clones identified by single-cell RNAseq, highlighting luminal progenitor (LP), basal and alveolar (Alv) identities. **(b)** Related to Figure 5b, caviar plots showing the clonal composition of the two additional mammary glands analysed from a 2-month-old and a 6-month-old mouse. Cells are coloured according to transcriptome-defined epithelial identity. **(c)** Median cell fate transition scores as a function of barcode-generation probability (Pgen) threshold evaluated across different clone sizes. Statistical significance was assessed by ANOVA. ****, p-value < 0.0001; ***, p-value < 0.001. **(d)** Bulk DNA sequencing of lineage barcodes from sorted mutant luminal and basal cells isolated from four mammary glands from four independent mice. Circle size is proportional to clone size. Lines connect the same clone across epithelial identities. **(e)** Epithelial identity composition within individual clones identified in mammary glands from late-stage mice. Epithelial identities were assigned according to transcriptomic clustering. **(f)** Relationship between identity-switching score and clone size. The identity-switching score was calculated as the fraction of cells adopting a non-LP identity within each clone. Colour indicates the number of LP cells within each clone. **(g)** Representative organoid-formation assays using CreN basal cells (left), analyzed by immunofluorescence. Total numbers of analyzed structures are indicated. Scale bar: 50µm. **(h)** Representative examples of structures obtained by organoid-formation assays using CreP luminal cells (left), analyzed by immunofluorescence. Scale bar: 50µm.

**Extended Data Figure 12.**
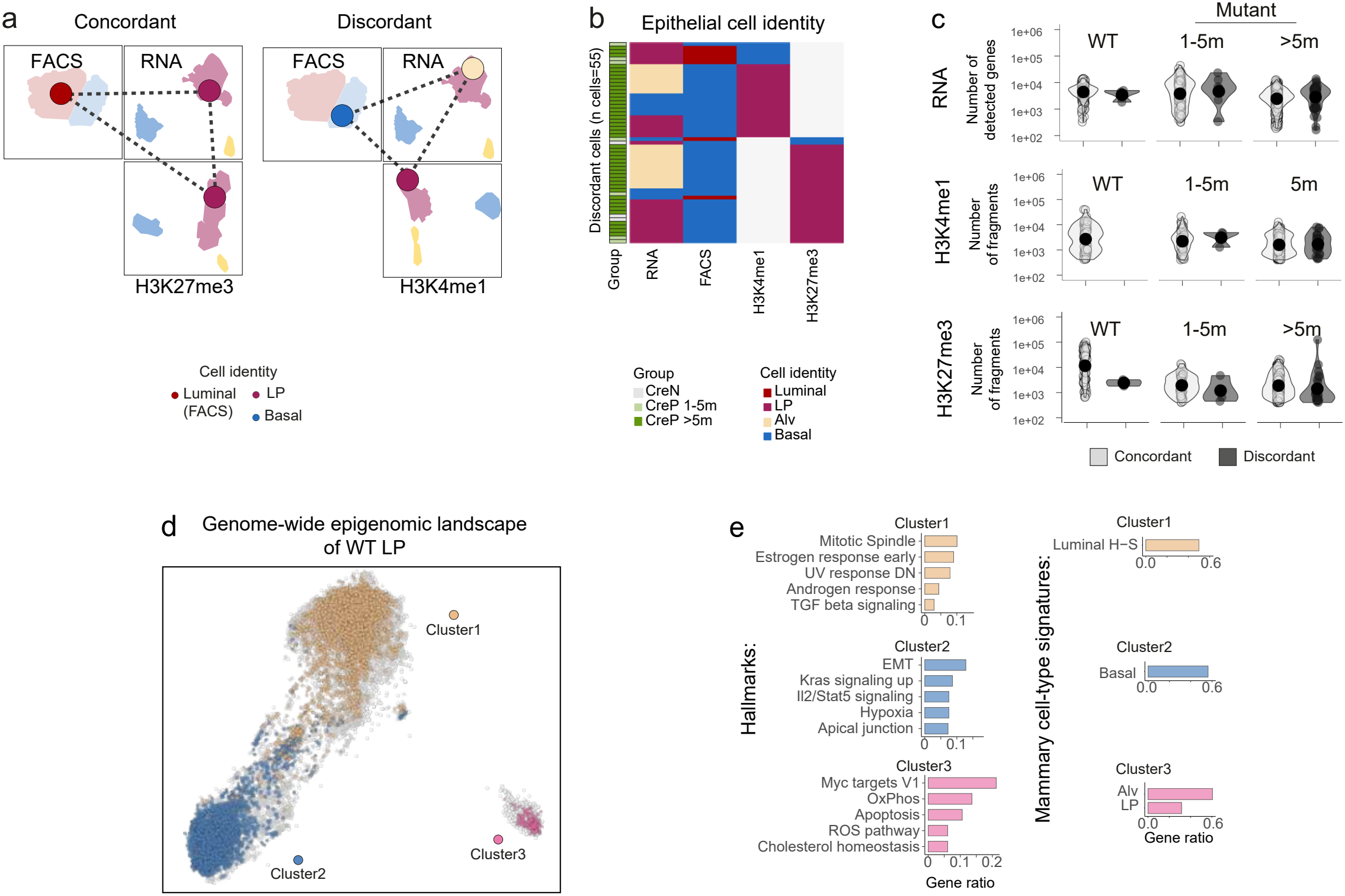
Related to relaxation of epigenomic constraints **(a)** Representative examples of concordant and discordant epithelial identities across modalities in WT LP and mutant cells. Concordant cells maintain consistent epithelial identity across FACS, transcriptomic and epigenomic modalities, whereas discordant cells display mismatches across identities. **(b)** Heatmap showing epithelial identity assignments for discordant cells based on FACS, transcriptomic and epigenomic annotations. **(c)** Number of detected features per cell in RNA, H3K4me1 and H3K27me3 datasets for concordant and discordant cells. **(d)** UMAP representation of the genome-wide epigenomic landscape of WT LP cells. Each point represents one gene positioned according to combined gene-expression and gene-activity features, revealing three major gene clusters. **(e)** Functional enrichment analysis of the gene clusters shown in (d). Left, hallmark pathways enriched in each cluster (top five significantly enriched pathways; adjusted p-value < 5.0 × 10^-2^). Right, mammary epithelial gene signatures enriched in each cluster (adjusted p-value < 5.0 ×10^-2^).

**Extended Data Figure 13.**
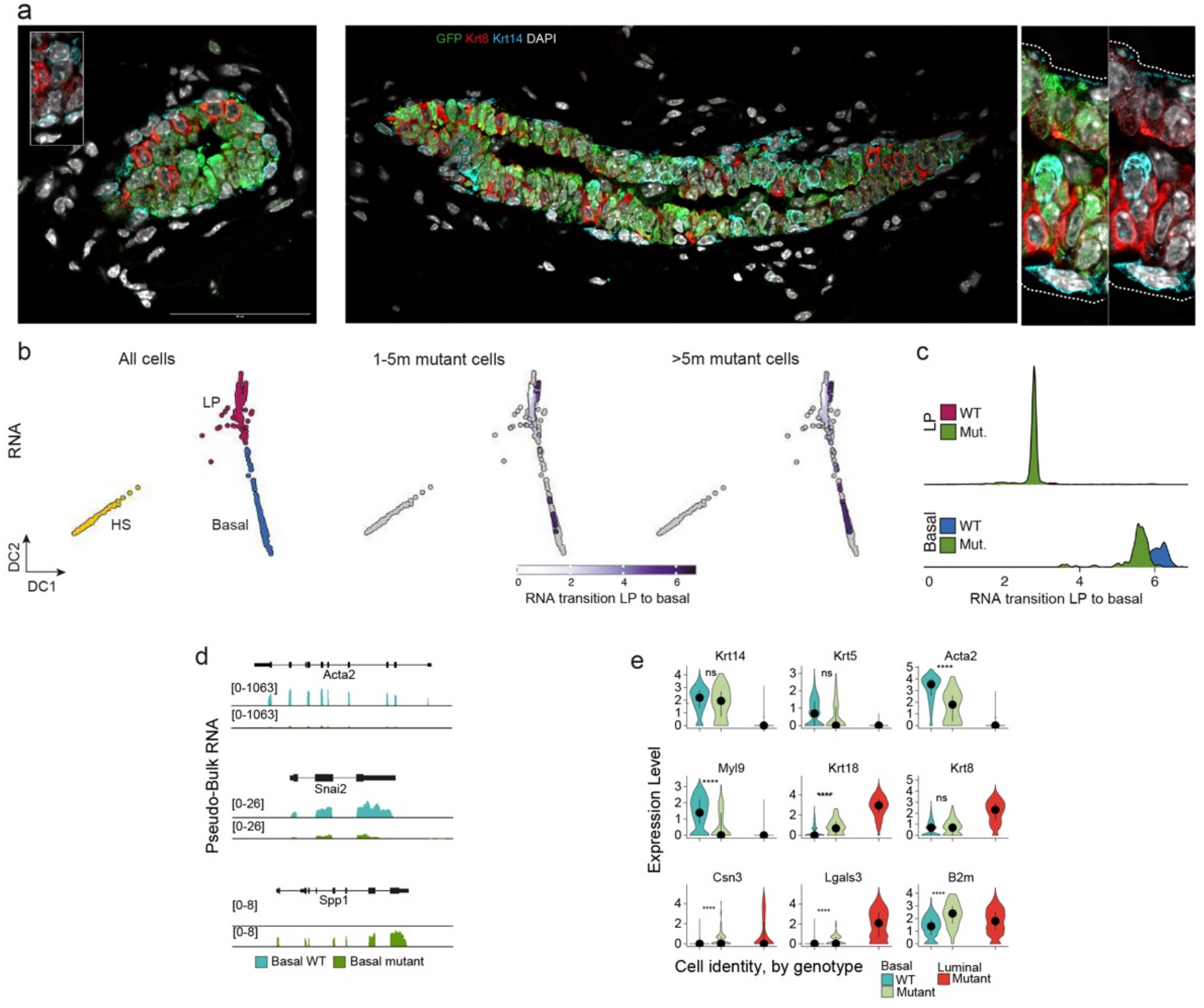
Related to mutant basal cells **(a)** Immunofluorescence images of late CreP mammary glands showing GFP+ cells (green) co-stained for Krt8 (luminal marker, red) and Krt14 (basal marker, cyan). The basement membrane is indicated by a dotted line. Scale bar, 50 μm. **(b)** Diffusion maps constructed from RNA profiles of all cells (WT and mutant). Left, all cells coloured according to transcriptomic cell-state annotations. Middle and rigth, mutant cells from mice before (middle) and after (rigth) 5 months of age, coloured according to RNA pseudotime. **(c)** Density distributions of RNA pseudotime values for WT basal cells, mutant basal cells, mutant LP cells and WT LP cells. **(d)** Pseudobulk expression profiles of three genes differentially expressed between mutant and WT basal cells. **(e)** Single-cell expression of nine marker genes across cell populations.

**Extended Data Figure 14.**
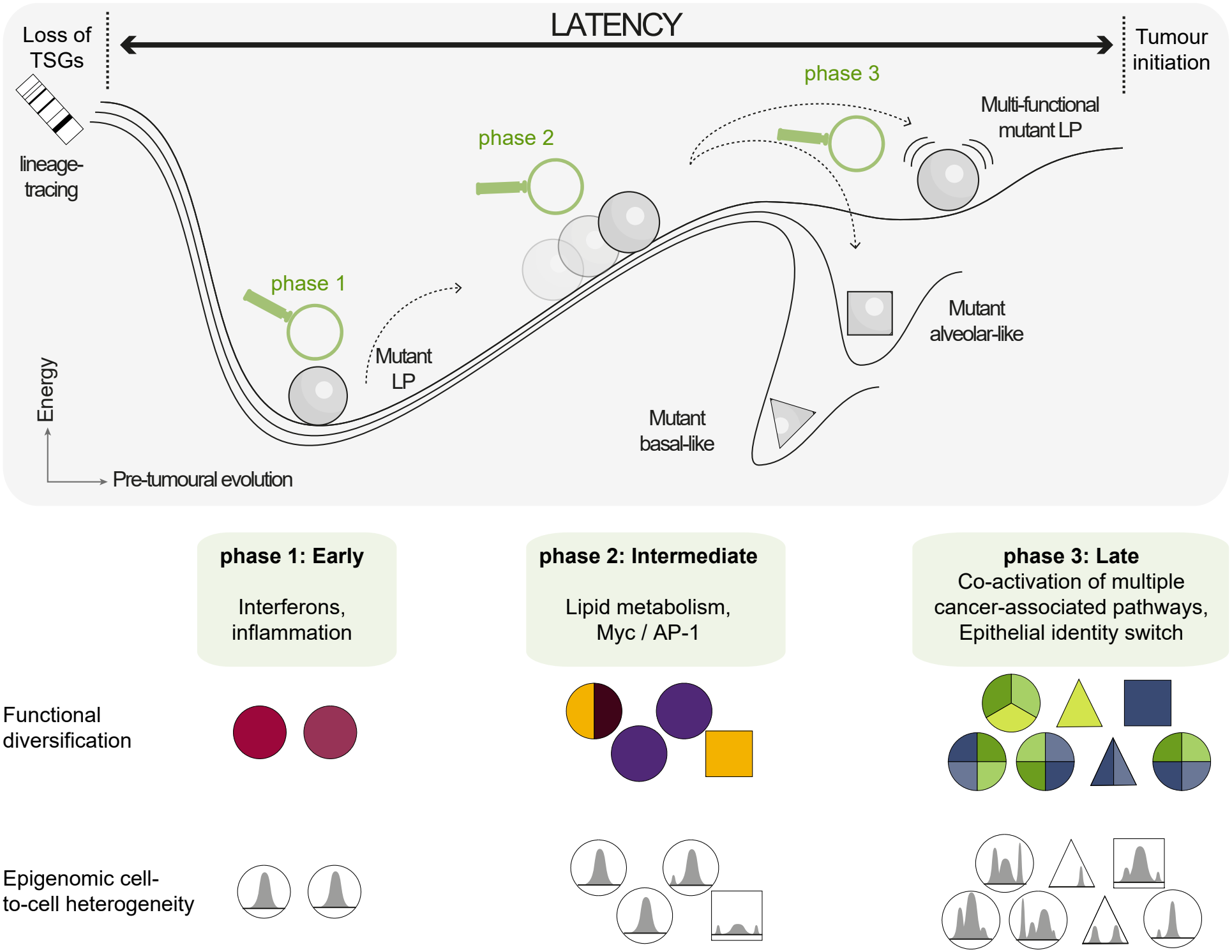
Proposed model of the pre-tumoural evolutionary trajectory following loss of Brca1 and Trp53. Following tumour suppressor gene (TSG) loss, mutant luminal progenitors (LPs) undergo a prolonged latency period during which they progressively diversify before tumour initiation. Phase 1 is characterized by activation of interferon and inflammatory programmes. Phase 2 is associated with lipid metabolism, Myc and AP-1 activation, together with the emergence of functional diversification. During phase 3, mutant LPs co-activate multiple cancer-associated functional programmes, acquire alternative epithelial identities, and display increased epigenomic cell-to-cell heterogeneity, generating multi-functional pre-tumoural cells preceding tumour initiation.

## Notes

### Competing Interest Statement

The authors have declared no competing interest.

